# Terminal-domain restraint and substrate-responsive polydispersity of spinach Rubisco activase

**DOI:** 10.64898/2026.12.16.774616

**Authors:** Kira DeVore, Bella Breen, Kazi Waheeda, Alexander Carsten, Pia Jackson-Sigler, Dewight R. Williams, Nancy C. Horton, Tsui-Fen Chou, Rebekka M. Wachter, Po-Lin Chiu

## Abstract

Rubisco activase (Rca), an AAA+ chaperone, releases inhibitory sugar phosphates from Rubisco active sites, yet green-type Rca remains the least resolved class. Available structures lack the N- and C-terminal domains, and how Rca assembly couples to Rubisco engagement is unclear. Here we combined structural modeling, biochemistry, circular dichroism spectroscopy, mass photometry, and electron microscopy to characterize spinach Rca (*So*Rca). Full-length *So*Rca populates a broad, rapidly exchanging oligomeric ensemble, whereas the isolated AAA+ module forms stable hexamers at nanomolar concentration and packs into one- and two-dimensional lattices, implicating the terminal domains as negative assembly modulators. A cryo-EM reconstruction of full-length *So*Rca is consistent with a hexameric ring. A peptide mimicking the Rubisco large-subunit N-terminus (N-RbcL) shifts the ensemble toward a discrete, likely hexameric species in a nucleotide-dependent manner without altering steady-state ATP turnover, whereas intact Rubisco-Rca complexes form rarely. These results reframe Rca polydispersity as substrate-responsive and suggest that release of the N-RbcL gates Rca engagement.

## INTRODUCTION

Ribulose-1,5-bisphosphate (RuBP) carboxylase/oxygenase (Rubisco), the carbon-fixing enzyme of the Calvin-Benson-Bassham cycle, carboxylates RuBP and cleaves the product into two 3-phosphoglyceric acids^1^, driving biomass accumulation in autotrophs.^2^ The active site is located at the interface of two antiparallel Rubisco large subunits (RbcLs) and requires carbamylation of a specific lysine for activation.^3^ RuBP binding to decarbamylated sites instead forms an inactive complex.^1,4–6^ Rubisco also intrinsically binds inhibitory sugar phosphates at its active site, including 2-carboxy-D-arabinitol 1-phosphate, D-xylulose-1,5-bisphosphate, and D-glycero-2,3-pentodiulose-1,5-bisphosphate.^6,7^ Its slow turnover, with reported rates of 3 s^-1^ *in vitro* versus 0.03 s^-1^ *in vivo*^8^, makes it a major bottleneck in photosynthesis. Rubisco activity is further tuned by subunit expression, post-translational modifications, and protein-protein interactions^9^, enabling responses to environmental and developmental cues.

One key regulator is Rubisco activase (Rca), a nuclear-encoded type I AAA+ (ATPases associated with diverse cellular activities) protein with a single ATPase module.^10–12^ Rca uses ATP hydrolysis to facilitate the release of intrinsic inhibitors from Rubisco active sites.^13^ Based on evolutionary origin, Rcas are categorized into three classes: CbbQO-type (chemoautotrophic bacteria), red-type (CbbX; proteobacteria and red-lineage phytoplankton), and green-type (higher plants and green algae).^5^ Green-type Rca has been reported to limit photosynthesis and productivity in land plants, particularly under heat stress.^14,15^

In green-type Rca, the single ATPase domain is flanked by an N-terminal domain (NTD) and a C-terminal domain (CTD). Crystal structures of truncated Rca from tobacco (*Nicotiana tabacum*; *Nt*Rca) and *Arabidopsis thaliana* (*At*Rca) reveal a conserved ATPase architecture^16,17^, including the nucleotide-binding site and substrate recognition elements. The structurally variable NTD is absent from prokaryotic Rca, such as *Halothiobacillus neapolitanus*.^18^ It is essential for Rubisco activation^19,20^ but reported not required for Rca assembly.^20^ In rice, hexamers containing some NTD-lacking protomers show higher ATPase and activase activities, indicating that the NTD restrains ATPase activity.^21^ The CTD also regulates ATPase activity.^22^ An α-isoform-specific C-terminal extension (CTE), generated by either separate genes or alternative splicing^23–27^, likely associates light-mediated, thioredoxin-dependent redox regulation via a conserved pair of cysteines.^28,29^ However, the structures and arrangement of these domains remain unresolved, leaving their regulatory mechanisms unclear.^17^

Higher-plant Rca is dynamic and polydisperse *in vitro*^30–33^, populating multiple oligomeric states from monomers to hexadecamers.^16,30–36^ Spinach (*Spinacia oleracea*) Rca (*So*Rca) maintains coexisting oligomer stoichiometries across broad subunit-concentrations and nucleotide ranges.^32,37,38^ *Nt*Rca oligomer heterogeneity increases with subunit concentration.^39^ Fluorescence correlation spectroscopy (FCS) data of cotton (*Gossypium hirsutum*) Rca (*Gh*Rca) suggested that higher-order assemblies are stacked open-ring hexamers.^40^ The hexamer is considered the functional state of *So*Rca^38^, *Nt*Rca, and cyanobacterial (*Nostoc* sp. PCC 7120) Rca (*Nos*Rca).^16,41^ As in other AAA+ proteins^42–45^, Rca assembly and function depend on subunit concentration and nucleotide states.^38,46,47^ High magnesium (Mg^2+^) levels promote hexamer formation in *Gh*βRca^40^ and *Nt*Rca.^46^ However, hexamer formation does not directly correlate with ATPase activity.^38^ Rca’s assembly state is nonetheless closely linked to Rubisco engagement and remodeling.^21,48,49^

Rubisco activation by Rca is species-specific.^50^ The prevailing threading model proposes that Rca unfolds part of RbcL by threading it through the central pore. This remodels the Rubisco active site, allowing the intrinsic inhibitor to be released.^16,21^ Hydrogen/deuterium exchange (HDX) and electron microscopy (EM) studies showed that red-type Rca interacts with Rubisco through the extended RbcL C-terminus.^48,51^ In contrast, the cryogenic electron microscopy (cryo-EM) structure of the Rubisco-Rca complex shows the N-terminal RbcL threaded through Rca central pore.^41^ This raises the question of whether activation mechanisms track with red- versus green-type lineage. In plants, biochemical assays and mutational scans showed that the N-terminal RbcL is required for Rca engagement.^19^ Sensor-2 motif mutagenesis of *So*Rca also indicated a direct interaction with this region.^52^ Plant Rca therefore likely engages the N-terminal RbcL, but whether it uses the cyanobacterial binding mode remains unknown. Despite these advances, green-type Rca remains the least mechanistically resolved of the three classes. All available Rca or Rubisco-Rca structures are limited to truncated constructs or the isolated ATPase module^5,16,17,41^, leaving the NTD, CTD and isoform-specific CTE unresolved, and the identity of the specific Rubisco element engaged and remodeled by green-type Rca is only partially defined.

Here, we combined structural modeling, biochemistry, circular dichroism (CD) spectroscopy, mass photometry (MP), and EM to examine how *So*Rca assembles and how assembly relates to Rubisco engagement. Full-length *So*Rca populates a broad, rapidly exchanging oligomeric ensemble, whereas the isolated AAA+ module forms stable hexamers at nanomolar concentrations and packs into ordered lattices, implicating the terminal domains as negative assembly modulators. A cryo-EM reconstruction of full-length *So*βRca is consistent with a hexameric ring, and AlphaFold3 modeling predicts that the terminal domains cluster on a single face. A peptide mimicking the N-terminal RbcL shifts the ensemble toward a discrete, likely hexameric species in a nucleotide-dependent manner without altering steady-state ATP turnover, whereas complexes with intact Rubisco form only rarely. These results reframe plant Rca polydispersity as substrate-responsive and suggest that unfolding of the N-terminal RbcL likely gates Rca engagement, the step at which a plant Rubisco-Rca complex is most likely to be captured for structural analysis.

## RESULTS

### Divergence of the NTD and CTD in plant Rca

Mature *So*Rca is generated by removal of an N-terminal chloroplast transit peptide (cTP; residues -57-0) upon import.^27^ We use mature-protein numbering throughout unless stated otherwise (mature residue 1 corresponds to precursor residue 59; UniProt P10871). The two isoforms span residues 1-414 (*So*αRca) and 1-377 (*So*βRca). Each comprises an NTD (residues 1-62), the AAA+ ATPase module (residues 63-360), and a CTD (residues 361-377). *So*αRca has an additional CTE (residues 378-414), containing the redox-switch cysteine pair C391 and C410 (**Fig. 1a**).

**Fig. 1.**
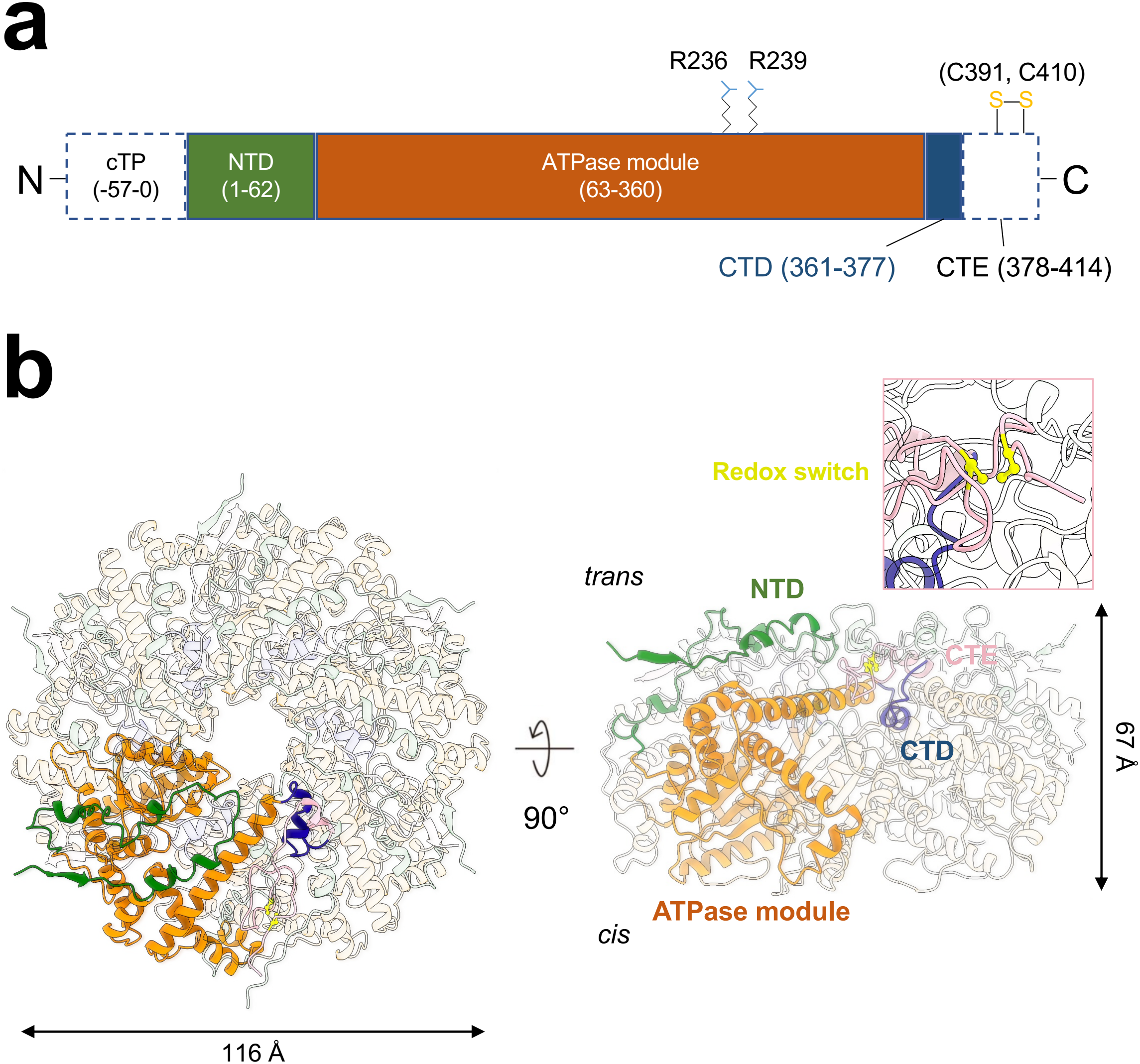
Domain organization and predicted hexameric structure of spinach Rubisco activase (*So*Rca). **a**, Domain organization of *So*Rca in mature protein numbering. The leading chloroplast transit peptide (cTP, residues -57-0; dashed box in the N terminus) is cleaved during chloroplast import. Mature *So*Rca comprises the N-terminal domain (NTD; residues 1-62; green), the AAA+ ATPase module (residues 63-360; orange), and the C-terminal domain (CTD; residues 361-377; blue). The α-isoform has an additional C-terminal extension (CTE; residues 378-414; dashed box in the C terminus) that contains a redox switch (C391 and C410). The arginine fingers (R236 and R239) are labeled. **b,** AlphaFold3-predicted structural model of the *So*αRca homohexamer in top view (left) and side view (right). Color codes follow the domain structures in **a**, and the CTE domain is shown in pink. The *trans* and *cis* faces of the ring are labeled. Inset, enlarged view of the CTE domain with the redox cysteine switch (yellow). The hexamer measures 116 Å in diameter and 67 Å in height.

The AAA+ ATPase module is conserved across species and comprises a Rossmann-fold α/β subdomain followed by an α-helical subdomain (**Fig. 1a**).^53^ The *So*Rca ATPase module shares 84.9%, 85.6%, 85.6%, and 58.6% sequence identity with the ATPase modules of *Os*Rca (*Orya sativa* subsp. japonica), *At*Rca, *Nt*Rca, and *Nos*Rca, respectively (**Supplementary Fig. S1**). *So*Rca contains the canonical AAA+ functional motifs, such as Walker A (residues 105-112), Walker B (D169), arginine fingers (R236 and R239), and Sensor-2 (residues 286-291). The NTD and CTD are less conserved among plant species (**Supplementary Table 1**). Cyanobacterial *Nos*Rca lacks a counterpart to the plant NTD but carries a C-terminal Rubisco small subunit-like (SSUL) domain^41^, implicated in carboxysome packaging.^54,55^ These divergent terminal-domain arrangements plausibly reflect distinct evolutionary routes of Rca adaptation to various environmental conditions.^18,50^

### Predicted full-length SoRca terminal domains pack on the trans face

To obtain a structural hypothesis for full-length *So*αRca, we used AlphaFold3 to predict monomeric and hexameric assemblies (**Fig. 1b**).^56^ The monomeric model exhibits high confidence within the AAA+ ATPase module (low predicted aligned error in residues 69-390) but substantially lower confidence in the NTD, CTD, and CTE (**Supplementary Fig. S2a**), consistent with limited structural templates. To our knowledge, no experimental structures of these regions are available for comparison.

To compare whether the model retains the fold pattern and inter-protomer interfaces, we superimposed the structures of the hexameric model (**Supplementary Fig. S2b**) with *Nt*Rca (PDB code: 3ZW6)^16^, obtaining an root-mean-square deviation (RMSD) of 0.703 Å (**Supplementary Fig. S3a**). Because the predicted model is symmetric, the model is presented as a closed form. The ATPase core of the predicted monomer closely resembles previously reported Rca structures.^16,41^ The packing of the adjacent ATPase module is mainly mediated through their α/β subdomains (**Supplementary Fig. S3b**). The terminal domains likely undergo reorganization upon oligomerization compared to the monomeric state (**Supplementary Fig. S2a**). Each NTD packs against its neighbor on the *trans* face of the hexamer, and the CTD and CTE are located on the same face, contacting the adjacent NTD. This arrangement suggests the terminal domains may modulate oligomerization and *trans*-face conformational change during substrate engagement. Because of the low modeling confidence in these regions, we presume this arrangement as a hypothesis to be tested rather than a structural result.

### Steady-state Rca oligomerization is transient and regulated by the NTD and CTD

Nucleotide binding has been reported to regulate *So*Rca activity and oligomerization.^33^ To examine this relationship, we incubated full-length *So*βRca at ADP:ATPγS molar ratios of 6:0, 2:4, 3:3, 4:2, and 0:6 and analyzed steady-state oligomeric distributions using analytical size-exclusion chromatography (SEC) (**Fig. 2a**). ATPγS, a slowly hydrolyzed ATP analog, was used to mimic the ATP-bound state. Based on prior *in vitro* observations, the loaded concentration (32 μM) should contain multiple oligomeric forms.^32,39,40^ This concentration is well above the Rca concentration estimated from chloroplast lysate (0.493 μM; calculated from the data provided by the previous study).^57^

**Fig. 2.**
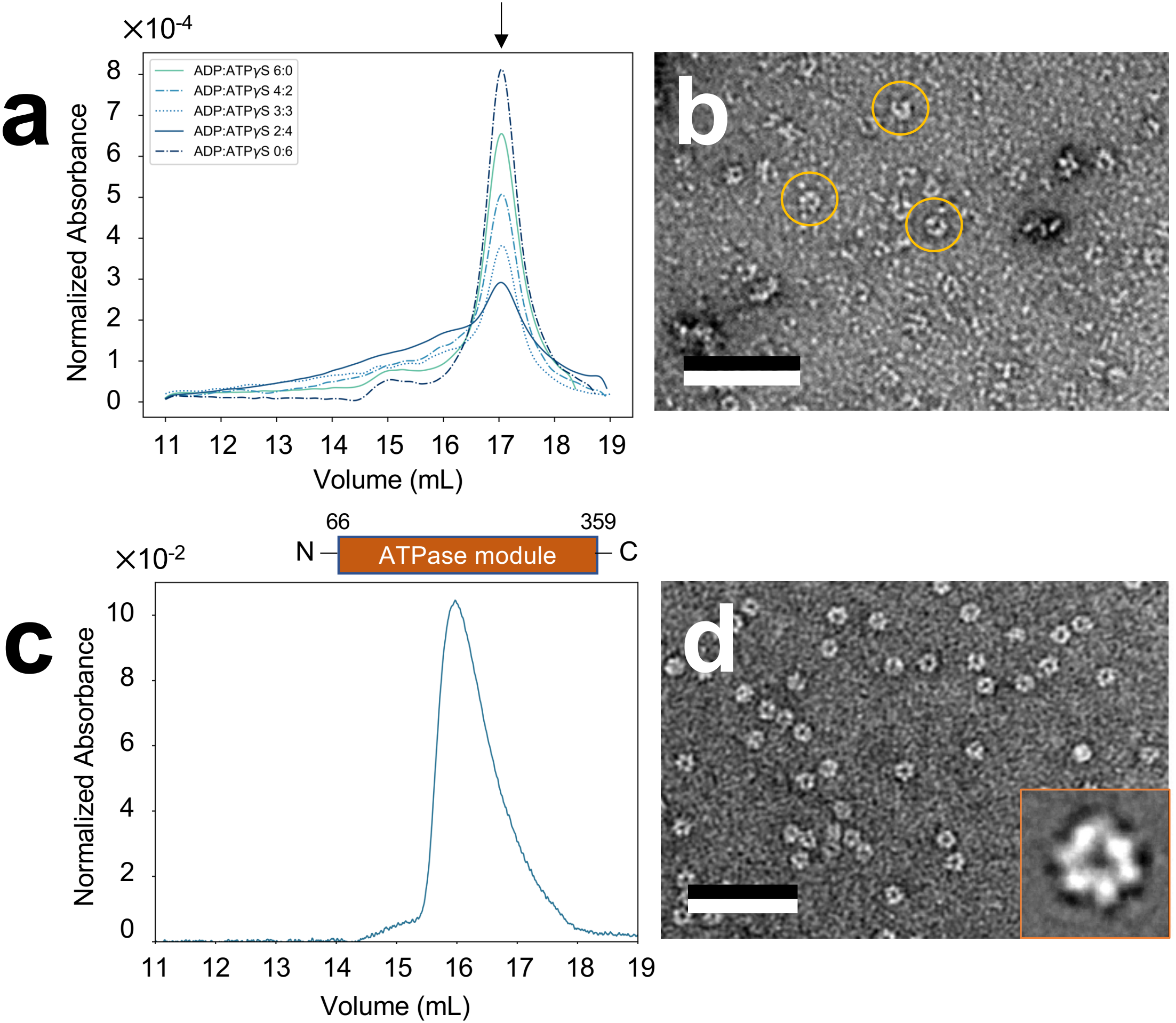
Oligomeric states of full-length *So*Rca and the isolated AAA+ module. **a**, Analytical size-exclusion chromatography (SEC) profile of full-length *So*βRca protein samples (32 μM monomer) at ADP:ATPγS ratios of 6:0, 4:2, 3:3, 2:4, and 0:6. Profiles are normalized to their area under the curve (AUC). Colors and styles of curves are labeled in the figure legend. The arrow indicates the overlaid peak fractions of Rca dimers (apparent mass ∼90 kDa by column calibration; **Supplementary Fig. S4**). **b,** Representative electron micrograph of negatively stained full-length *So*αRca in the presence of 2 mM ATPγS and 1 mM Mn^2+^. White contrast represents proteins and black for backgrounds. Three representative higher-order Rca oligomers are circled in yellow. Scale bar indicates 50 nm. **c,** SEC profile of the purified *So*Rca^66–359^ in the presence of 2 mM ATPγS and 1 mM Mn^2+^. The single peak fraction indicates the hexameric form of the Rca. **d,** Representative electron image of negatively stained truncated ATPase domain of *So*Rca^66–359^. Scale bar indicates 50 nm. Inset is one representative 2D class average of single particle images. Box side length is 223 Å.

Across nucleotide ratios tested, the SEC profiles showed a single, asymmetric peak at 17.0 mL (**Fig. 2a**), corresponding by calibration to an apparent mass of 90 kDa, near the 83.8 kDa expected for a *So*βRca dimer (**Supplementary Fig. S4**). A leading shoulder (12-15 mL) indicated a mixture of oligomeric species, thus confirming the polydisperse assembly. The main-peak elution volume did not shift with nucleotide ratio, only the normalized peak amplitude varied, being the highest in ATPγS alone and lowest at ADP:ATPγS 2:4. Nucleotide occupancy thus likely shifts partitioning between a fast-exchanging small-oligomer pool and the high-order shoulder without creating a new, resolvable species. Because plant Rca subunits exchange on a second-to-minute timescale^47^, a rapidly interconverting ensemble migrates as a single weight-averaged boundary rather than as separate peaks.

Because negatively stained specimens are adsorbed and fixed on a carbon film, negative-stain EM can trap transient Rca oligomers that SEC averages over. We therefore imaged full-length *So*αRca with 2 mM ATPγS by negative-stain EM. Images showed larger, higher-order oligomers and smaller assemblies (**Fig. 2b**), indicating that higher-order oligomers are present. Some ring-shaped particles matched the size of the predicted hexamer model (**Fig. 1b**), but most could be assigned to a specific oligomeric state. This distribution qualitatively agrees with the leading shoulder of the SEC profile, suggesting that the dominant SEC boundary reports a population average rather than an absence of large species.

### The ATPase domain is responsible for spinach Rca hexamer formation

Hexameric rings have been observed for Rca from tobacco, *Nostoc* sp. PCC7120, and the bacteria *Rhodobacter sphaeroides* and *Acidithiobacillus ferrooxidans*.^16,41,51,58^ In these structures, the AAA+ ATPase module provides a large buried surface area at inter-subunit interfaces, suggesting a critical role in hexamer formation.^59^ Given the domain organization and sequence identity shared by *So*Rca and *Nt*Rca, we tested whether the *So*Rca ATPase module alone forms hexamers using a construct spanning residues 66-359 (*So*Rca^66–359^). Its SEC profile showed a single prominent, near-symmetric peak at 16.0 mL, corresponding by calibration to 200 kDa, near the 196 kDa expected for a hexamer of the 32.7-kDa construct (**Fig. 2c**). Two-dimensional (2D) image class averages of negatively stained *So*Rca^66–359^ at 35 nM further revealed homogeneous ring-shaped particles of 14.5 nm in diameter, consistent with hexamers (**Fig. 2d** and **Supplementary Fig. S5**).

The isolated ATPase module thus suffices for hexamer formation at nanomolar subunit concentration, where full-length Rca reportedly forms predominantly small oligomers.^32,38^ The NTD and CTD are not required for oligomerization but likely act as negative modulators that broaden the oligomer distribution (**Fig. 2a**).

### The Rca ATPase module can pack against ring surfaces or edges

To probe the assembly mechanism, we vitrified *So*Rca^66–359^ protein samples at a range of subunit concentrations in the presence of ATPγS for cryo-EM visualization. At 64 μM, cryo-EM images showed predominantly dispersed particles, together with short one-dimensional (1D) arrays of an estimated 10-40 asymmetric units (**Fig. 3a**). At 32 μM and 1 μM, by contrast, extensive 2D and three-dimensional (3D) crystals were observed (**Fig. 3b-c**), indicating a strong propensity of the ATPase module to pack into higher-order, higher-dimensional lattices. The reduced lattice formation at the highest subunit concentration may reflect non-optimal crystal nucleation conditions^60^ or kinetic trapping during the rapid blotting step of plunge freezing.^61^

**Fig. 3.**
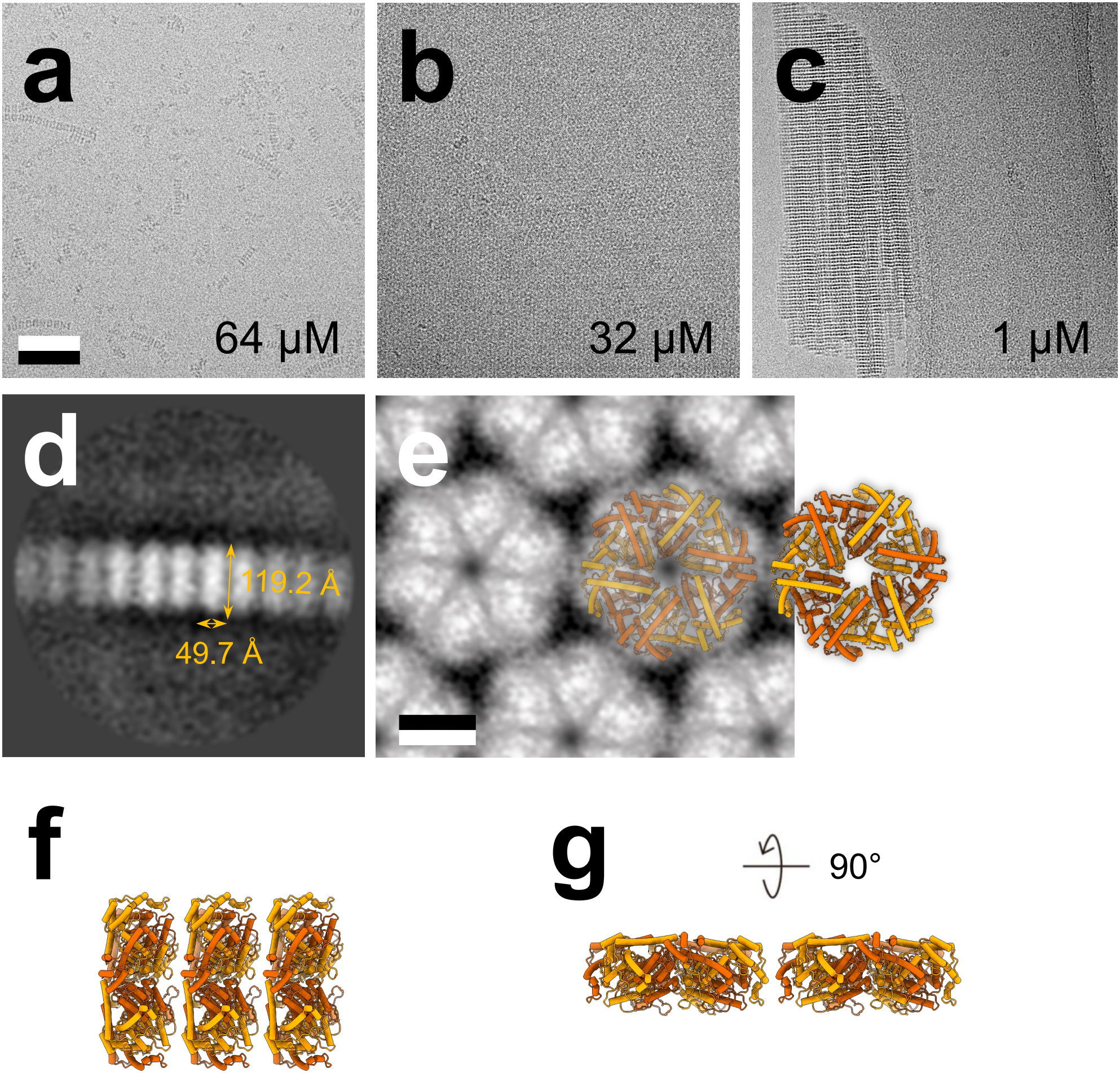
Cryo-EM image analysis of *So*Rca^66–359^ assembly. **a**, Representative micrograph of *So*Rca^66–359^ plunge frozen at 64 μM, showing one-dimensional (1D) arrays. Arrays are short and heterogeneous in length, containing 3-40 asymmetric units. **b,** Two-dimensional (2D) arrays of *So*Rca^66–359^ plunge frozen at 32 μM. **c,** Three-dimensional (3D) arrays of *So*Rca^66–359^ plunge frozen at 1 μM. Scale bar indicates 50 nm (the same for **b** and **c**). **d,** Reference-free 2D projection average of selected 1D array segments. The array segment shows a width of 119.2 Å with an axial repeat of 49.7 Å. Box side length is 563.5 Å. **e,** 2D projection map of 2×2 unit cells of *So*Rca^66–359^ 2D crystal reconstructed at 4.5 Å resolution. Lattice parameters: *a* = 115.0 Å, *b* = 115.0 Å, and γ = 120°. Scale bar indicates 50 Å. AlphaFold3-predicted structure is overlaid on two asymmetric unit cells. **f,** Model of the 1D array built from AlphaFold3-prediced hexameric structures stacked face to face. The stacking face (*cis* or *trans*) was not resolved. **g,** Model of the 2D crystal packing built from the predicted structures, in top and side views.

To characterize the 1D arrays, we subjected selected array segments to reference-free 2D alignment, classification, and averaging. Class averages resolved a repeating unit with an axial rise of 49.7 Å and a width of 119.2 Å (**Fig. 3d**), matching the height and diameter of the predicted Rca hexamer (**Fig. 1b**).

The arrays therefore consist of hexameric rings stacked face-to-face along their pseudo-six-fold axis, with little or no interdigitation between neighboring rings. Since the arrays captured were short and poorly ordered, the averages could not distinguish the two faces or assign the stacking mode.

*So*Rca^66–359^ ATPase modules also pack into 2D arrays. In contrast to the axial packing in 1D arrays, hexamers in 2D crystals pack side by side in a single layer (**Fig. 3e**). Using Fourier filtering and unbending^62^, a project map was calculated at 4.5 Å resolution (**Supplementary Table 2; Supplementary Fig. S6**), with lattice parameters of *a =* 115.0 Å, *b* = 115.0 Å, and γ = 120°. Calculation of internal phase residuals was consistent with plane group *p*6 (**Supplementary Table 3**).^63^ Since the phase residual for *p*6 (42.3°) was lower than those of *p*32_1_ (67.5°) and p3_1_2 (70.1°), all hexamers in the 2D lattices arrange in the same orientation (**Fig. 3e** and **Supplementary Table 3**). The *p*6 symmetry of the 2D crystal is consistent with a closed, six-fold symmetric ring under our conditions in the absence of Rubisco. The top view of the AlphaFold3-predicted symmetric *So*Rca^66–359^ model fits the projection map, suggesting a conserved hexameric architecture (**Fig. 3e**). Therefore, without the NTD and CTD, the ATPase modules can pack against their ring surfaces or edges.

### Terminal domains preserve secondary structure during hexamer assembly and prevent ring stacking

The NTD and CTD are critical for organizing Rca assembly and regulating its function.^21,41^ To test whether these terminal domains undergo structural transition during assembly, we compared experimental circular dichroism (CD) spectra of full-length *So*βRca and the *So*Rca^66–359^ ATPase module with SESCA-simulated spectra derived from their predicted monomeric and hexameric models (**Fig. 4a** and **b**). For both constructs, the simulated monomeric and hexameric spectra were nearly identical above 200 nm and reproduced the minima near 208 and 222 nm, although the experimental spectra exhibited weaker negative ellipticity. Relative to prediction, full-length *So*βRca exhibited a weaker band and a 1-nm blue shift in the zero-crossing, potentially reflecting terminal domain flexibility, whereas the ATPase module showed a stronger band than predicted with no shift (**Supplementary Tables 4**). Because the predicted assembly-dependent difference is smaller than the deviation between measured and simulated spectra, the CD data agrees with undetectable structural changes in secondary-structure level.

**Fig. 4.**
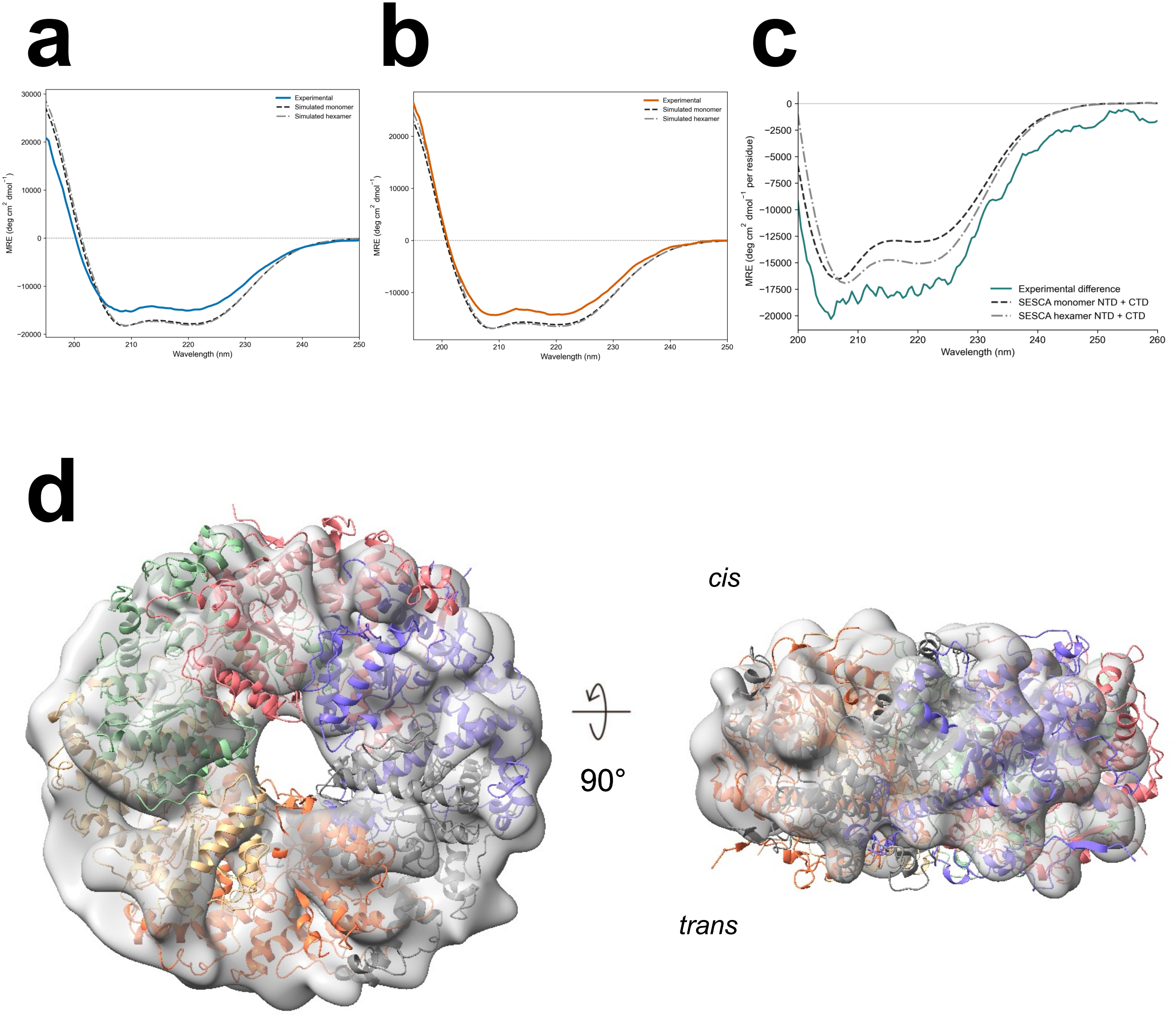
Circular dichroism (CD) spectroscopy and single-particle cryo-EM reconstruction of the full-length *So*βRca. **a** and **b,** CD spectra of full-length *So*βRca (blue) and *So*Rca^66–359^ (orange), respectively. Experimental spectra (solid lines) versus SESCA-simulated spectra of monomeric (dashed lines) and hexameric (dash-dot lines) AlphaFold3-predicted models are plotted for full-length *So*βRca and *So*Rca^66–359^. **c,** Comparison of the experimental difference CD spectrum with SESCA-predicted spectra of the combined NTD and CTD extracted from monomeric and hexameric full-length *So*βRca models. **d,** Cryo-EM reconstruction of full-length *So*βRca (grey surface) docked with the hexameric AlphaFold3-predicted model (cartoon). Each protomer is in a different color. A sigma value of 0.0205 was used for filtering.

Residue-weighted subtraction of the experimental spectra revealed a broad negative band between 205 and 225 nm attributed to the terminal domains (**Supplementary Fig. S7a**). SESCA simulations of the combined NTD and CTD reproduced the general profile of the experimental difference spectrum, with the hexamer-derived spectrum exhibiting better agreement between 208 and 240 nm (**Fig. 4c** and **Supplementary Fig. S7b**). The hexamer-derived spectrum exhibited approximately 16% more negative ellipticity at 222 nm than the monomer-derived spectrum (**Supplementary Fig. S7c**), consistent with an increased α-helical contribution, suggesting that hexamerization may involve local changes in secondary structures within the terminal domains that are less apparent in the full-length spectra. Remaining discrepancies may reflect higher-order oligomerization, interdomain interactions, or experimental and modeling uncertainties.

To visualize full-length *So*βRca, we used cryo-EM to image vitrified samples prepared at a subunit concentration of 60 μM during plunge freezing (**Supplementary Fig. S8**). Unlike *So*Rca^66–359^, stacking of hexamers and array formations were not observed, possibly due to the presence of the NTD and CTD interfering with the stacking of *So*Rca hexamers. The 3D reconstruction reached 10.5 Å resolution, showing surface features of the Rca assembly (**Fig. 4d** and **Supplementary Fig. S9**). A lower-resolution reconstruction could be due to the intrinsic flexibility of the ring structure or molecular heterogeneity of the particle population. Docking of the predicted *So*βRca hexamer model confirms the ring structure of the complex and likely the arrangements of NTD and CTD predicted by the AlphaFold3 program.

### Plant Rubisco large subunit plays a role in assembling the Rca hexamer

The cyanobacterial *Nos*Rubisco-Rca structure shows the N-terminal RbcL threaded through the Rca pore^41^, suggesting how Rca may remodel the Rubisco active site to release sugar phosphates. Plant Rca likewise engages the N-terminal RbcL^19^, and helix H9 of Rca recognizes the βC-βD loop of RbcL, a specificity first defined with *So*Rca and *Nt*Rca.^52,64,65^ We therefore tested whether an isolated peptide mimicking the spinach N-terminal RbcL, the presumed unfolded substrate segment, could engage and stabilize plant Rca. We synthesized the peptide comprising the first 28 residues of spinach RbcL (*So*RbcL^1–28^) to ensure that the length is sufficiently long to span the Rca pore (**Fig. 5a**). The peptide was incubated with full-length *So*βRca at various ADP:ATPγS ratios *in vitro* and subsequently analyzed by SEC.

**Fig. 5.**
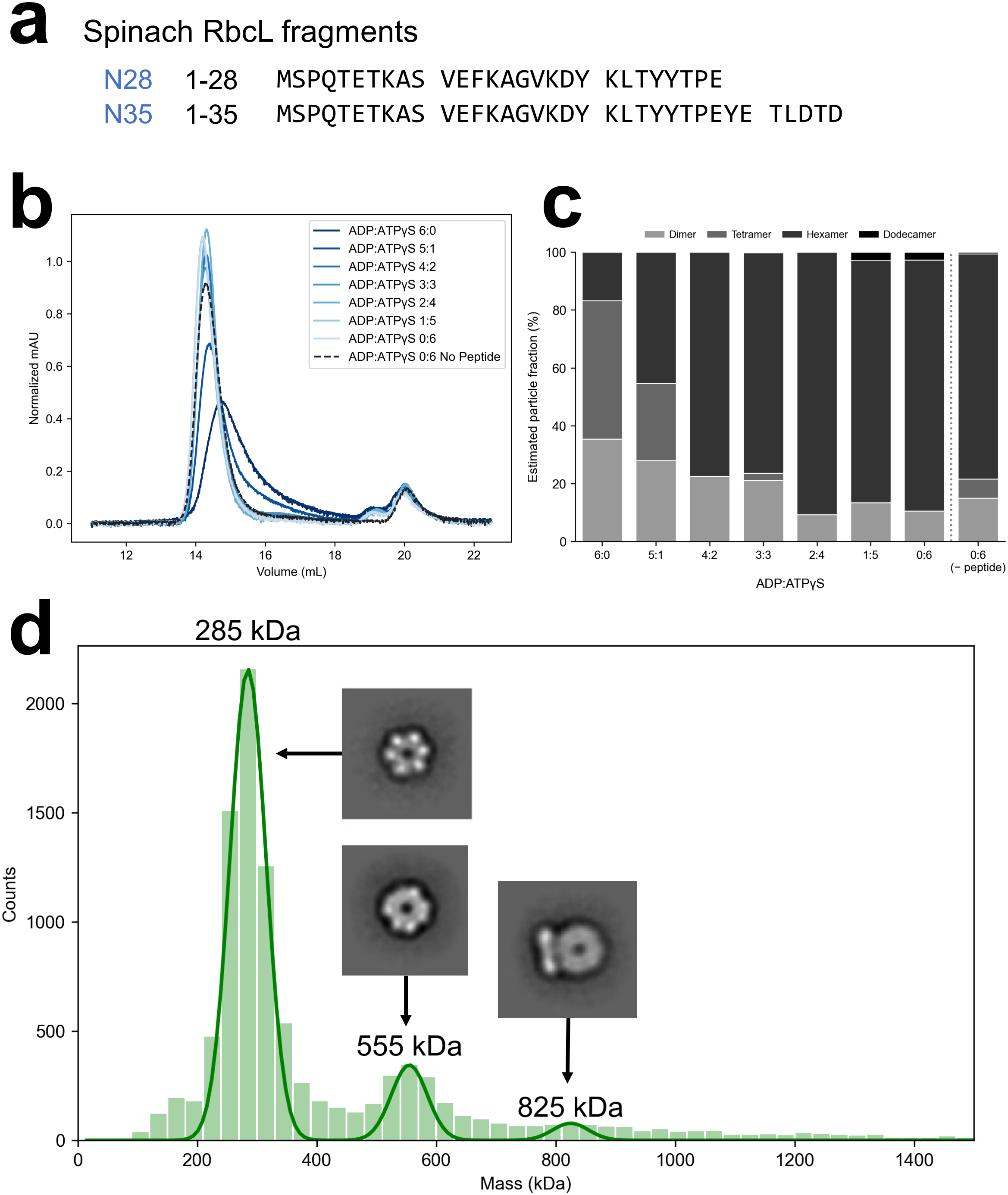
Structural analysis of the interaction between *So*Rca and N-terminal *So*RbcL. **a**, Designed mimics for spinach N-terminal RbcL (*So*RbcL) sequence. **b,** SEC profile of *So*βRca protein samples incubated with a 28-residue N-terminal RbcL peptide under various ADP:ATPγS ratios of 6:0, 5:1, 4:2, 3:3, 2:4, 1:5, and 0:6. Colors and styles of curves are labeled. Solid blue lines represent Rca incubated with peptide, with progressively lighter shades indicating increasing ATPγS content. Chromatograms were normalized against individual area under curves (AUC). **c,** Nucleotide- and peptide-dependent oligomeric distribution of full-length *So*βRca. The relative particle fractions of dimers, tetramers, and hexamers, and dodecamers were estimated by calibration-constrained Gaussian deconvolution of SEC profiles at varying ADP:ATPγS ratios in the presence of *So*RbcL^1–28^. The vertical dotted line separates the peptide-containing samples from the ATPγS-only control without peptide. **d,** Mass distribution of particles detected by mass photometry (MP) for spinach Rubisco-Rca assembly. Histogram shows the distribution of measured particle masses, with the fitted population distribution shown in green. Three major populations were identified with apparent molecular masses centered at approximately 285, 555, and 825 kDa, representing hexameric Rca, Rubisco, and the Rubisco-Rca assembly. Representative two-dimensional (2D) class averages of negatively stained *So*Rubisco-βRca assembly are overlain.

The assembly produced a discrete SEC peak consistent with a stabilized *So*βRca hexameric species, distinct from the broader polydisperse profile observed for *So*βRca alone (**Fig. 2a**), indicating that RbcL^1–28^ binding favors a specific hexameric packing arrangement. Increasing the relative abundance of ATPγS resulted in earlier elution and narrowing of the major SEC peak, whereas ADP-rich conditions exhibited later elution and increased peak broadening (**Fig. 5b**). Under ATPγS-only conditions, comparison of the SEC profiles in the presence and absence of *So*RbcL^1–28^ revealed earlier elution and an approximately 18% reduction in peak width upon peptide addition (**Supplementary Fig. S10a**). The absorbance-weighted mean elution volume decreased from 15.3 mL under ADP-only conditions to 14.4 mL under ATPγS-only conditions and from 14.6 to 14.4 mL upon peptide addition under ATPγS-only conditions (**Supplementary Fig. S10b**).

Gaussian peak deconvolution assuming dimeric, tetrameric, hexameric, and dodecameric assemblies suggested a redistribution toward higher-order oligomers, with the estimated combined abundance of hexamers and dodecamers increasing from 17% under ADP-only conditions to 89% under ATPγS-only conditions. Furthermore, addition of *So*RbcL^1–28^ under ATPγS-only conditions increased the estimated abundance of higher-order assemblies from 78% to 89% (**Fig. 5c**). Together, these results suggest that ATPγS favors higher-order *So*βRca assembly and that association with the N-terminal RbcL segment may further promote or stabilize these assemblies, although contributions from changes in hydrodynamic conformation cannot be excluded.

To test whether peptide binding is coupled to the catalytic cycle, we measured steady-state ATP hydrolysis by full-length *So*βRca with and without *So*RbcL^1–35^ at 1 mM ATP (**Table 1**). Rates normalized to hexamer concentration were indistinguishable with and without peptide at 37°C (2.57 *vs.* 2.81 and 2.02±0.13 *vs.* 1.94±0.02 μM Pi min^-1^ μM^-1^ at 11 and 24 minutes), at room temperature (1.66 *vs.* 1.76 and 1.58±0.13 *vs.* 1.51±0.05), and at 4°C (0.58 *vs.* 0.65 and 0.47±0.02 *vs.* 0.46±0.01). The same held at twice the Rca concentration (1.28±0.02 *vs.* 1.24±0.06 at 37°C, 24 minutes). Across all paired measurements, the peptide changed the rate by -14% to +12% with no consistent direction. Thus, under these conditions, *So*RbcL^1–35^ does not detectably alter ATP turnover by *So*βRca. This suggests that the *So*RbcL^1–35^-induced *So*βRca hexamer formation occurs independently of ATP turnover, consistent with a structural or scaffolding role for the N-terminal RbcL segment rather than a direct effect on the catalytic cycle.^19,41^ We note the limitation that a steady-state bulk rate can be insensitive to a redistribution among oligomeric states if the species involved have similar specific activities. Without a measured affinity for the peptide, an unchanged rate also cannot be distinguished from low peptide occupancy under the assay conditions. This provides a structural rationale for the previous observation that hexamer content and ATPase activity are not simply correlated in full-length plant Rca^38^, and it is consistent with the increased ATPase activity of the NTD-truncated *Os*Rca.^21^

**Table 1.**
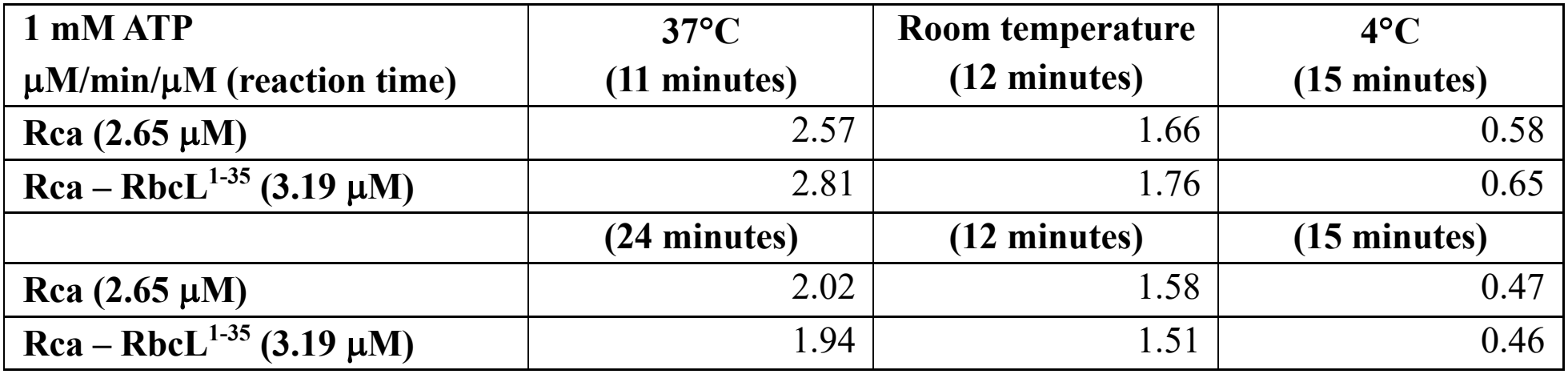
ATPase activities of spinach Rubisco activase with and without RbcL^1–35^ at various temperatures.

| **1 mM ATP<br>µM/min/µM (reaction time)** | **37°C<br>(11 minutes)** | **Room temperature<br>(12 minutes)** | **4°C<br>(15 minutes)** |
|---|---|---|---|
| **Rca (2.65 µM)** | 2.57 | 1.66 | 0.58 |
| **Rca – RbcL<sup>1-35</sup> (3.19 µM)** | 2.81 | 1.76 | 0.65 |
|  | **(24 minutes)** | **(12 minutes)** | **(15 minutes)** |
| **Rca (2.65 µM)** | 2.02 | 1.58 | 0.47 |
| **Rca – RbcL<sup>1-35</sup> (3.19 µM)** | 1.94 | 1.51 | 0.46 |

### Assembly of Rubisco-Rca and interactions between Rubisco and Rca

To characterize the binding of plant Rca with Rubisco, we purified spinach Rubisco (*So*Rubisco) from leaf tissue and assembled it with recombinant full-length *So*βRca. Mass photometry (MP) of the assembly resolved three populations at 285, 555, and 825 kDa (**Fig. 5d**). The 555-kDa population matches the 536 kDa calculated for the *So*Rubisco holoenzyme and the 825-kDa population is close to the 788 kDa expected for the Rubisco holoenzyme and *So*βRca hexamer. We therefore assign the 825-kDa population to a Rubisco-Rca species, which was detectable by represented a minor fraction of the particles. Negative-stain EM was consistent with this low occupancy (**Supplementary Fig. S11**). 2D class averages from single-particle image analysis are consistent with a side-on contact between Rca on the Rubisco holoenzyme (**Fig. 5d**).

The contrast with the peptide experiments may indicate that a free N-terminal RbcL peptide readily engages *So*Rca and reorganizes its assembly, whereas the same N-terminus presented in the context of the intact holoenzyme does not. A possible explanation is that in inhibited Rubisco, the N-terminal RbcL is ordered and packed against the Rubisco holoenzyme and must be locally released before Rca can capture it. Two alternatives cannot be excluded: a weak or transient Rubisco-Rca affinity under our assembly conditions, or heterogeneity of the purified Rubisco. We note that the cyanobacterial complex (PDB code: 6Z1F) was captured on a closed, CABP-inhibited Rubisco, so active-site closure alone does not preclude engagement. Our observation on *in-vitro* assembly of spinach Rubisco and Rca corroborated this view, which resulted in very rare Rubisco-Rca complexes. This could lead to a hypothesis that the N-terminal RbcL must present a specific conformation, allowing Rca to engage. Some processes may be required to initialize the release or unfolding of the N-terminal RbcL for Rca engagement.

## DISCUSSION

Here we present a structural and biochemical characterization of spinach Rca to examine its assembly and how it may remodel Rubisco. Rca is a catalytic chaperone suggested to have co-evolved with Rubisco.^51,58,66–68^ In rice, overproduction increased grain yield under sufficient nitrogen^69^, whereas Rca overexpression decreased CO_2_ assimilation by reducing Rubisco content.^70–73^ These results suggest that the Rubisco-to-Rca balance, rather than the abundance of either protein alone, constrains assimilation, making the Rubisco-Rca interaction an engineering target. However, Rca flexibility and species variability have hindered high-resolution structure determination of the full-length complex. We show that the AAA+ ATPase module suffices for hexamer formation, with the terminal domains as regulators. The assembling process with engaging the substrate does not alter the bulk ATP turnover. Also, the N-terminal RbcL unfolding process could be critical for Rca to access for activation.

In our cryo-EM analysis, lower subunit concentrations of *So*Rca^66–359^ favor the formation of well-ordered 2D and 3D arrays, whereas higher concentrations yield dispersed particles and disordered 1D assemblies (**Fig. 3**). This can be partially rationalized by the classical nucleation theory that predicts an optimal supersaturation window for ordered crystal growths.^74,75^ Lower concentration may favor the nucleation for the growth of well-ordered arrays, whereas excess proteins at non-optimal high concentration may drive spatially dense nucleation that kinetically traps the protein into disordered or anisotropic 1D arrays before a stable lattice can propagate.^60^ Another likelihood could be the blotting step during plunge freezing as it dramatically increases protein concentration, which may reach the optimal crystallization range within the thin vitreous layer for the growth of well-ordered crystallines.^61^

In the packing of the *So*Rca^66–359^ 1D array, inter-ring contacts must be mediated by the *cis* and/or *trans* faces of the ring, which allows three possible arrangements, *cis-trans*, *cis-cis*, or *trans-trans*. In full-length *So*Rca, the NTD sits on the *cis* face and would make the two faces of the ring structurally distinct^21^ likely disrupting the interacting interfaces between faces. Without the terminal domains, the *cis* and *trans* faces of the ATPase ring are expected not to alter the inter-protomer interface established by ATPase modules. The *cis* face carries the elements implicated in Rubisco engagement, including the pore loops, helix H3, and the α4-β4 loop.^21^ Only *trans-trans* stacking would leave this surface exposed on every ring. Because the arrays were formed by only the ATPase module, they may reflect self-association of surfaces that are normally shielded by the terminal domains in full-length Rca.

We hypothesize that the N-terminal RbcL must be unfolded before Rca can engage it. Studies of *Arabidopsis* Rubisco and Rca showed that inactive, ligand-bounded Rubisco adopts a closed active site in which the N-terminal RbcL is suggested to be ordered^19^, a conformation that could restrict Rca access. In the cyanobacterial Rubisco-Rca structure, however, the N-terminal RbcL is threaded through the Rca pore even though Rubisco is in a closed, CABP-inhibited state^41^, suggesting that active-site closure alone does not prevent engagement and that release of the N-terminus may be the limiting step. The RbcL N-terminus is conserved in higher plants and critical for Rca function^19^, as *Arabidopsis* Rca-mediated activation is sensitive to the RbcL mutation and truncation.^19^ By contrast, the N-terminal RbcL peptide did not alter *So*βRca ATP turnover in our assays, suggesting that this segment contributes to Rubisco engagement and remodeling rather than to ATP hydrolysis itself. The rare population of the intact Rubisco-Rca complexes in our experiments may also reflect heterogeneity of leaf-purified Rubisco.

Combining all the above data, we propose a mechanistic model of the assembly dynamics of the spinach Rca and how it activates Rubisco for catalysis (**Fig. 6**). Under physiological non-equilibrium conditions, continuous ATP hydrolysis and nucleotide exchange may drive dynamic transitions between various Rca oligomeric states. The presence of the NTD and CTD interfere with hexamerization, contributing to the oligomeric heterogeneity of full-length Rca. While ATP favors the formation of higher-order assemblies, substrate engagement further promotes and/or stabilizes these assemblies.

**Fig. 6.**
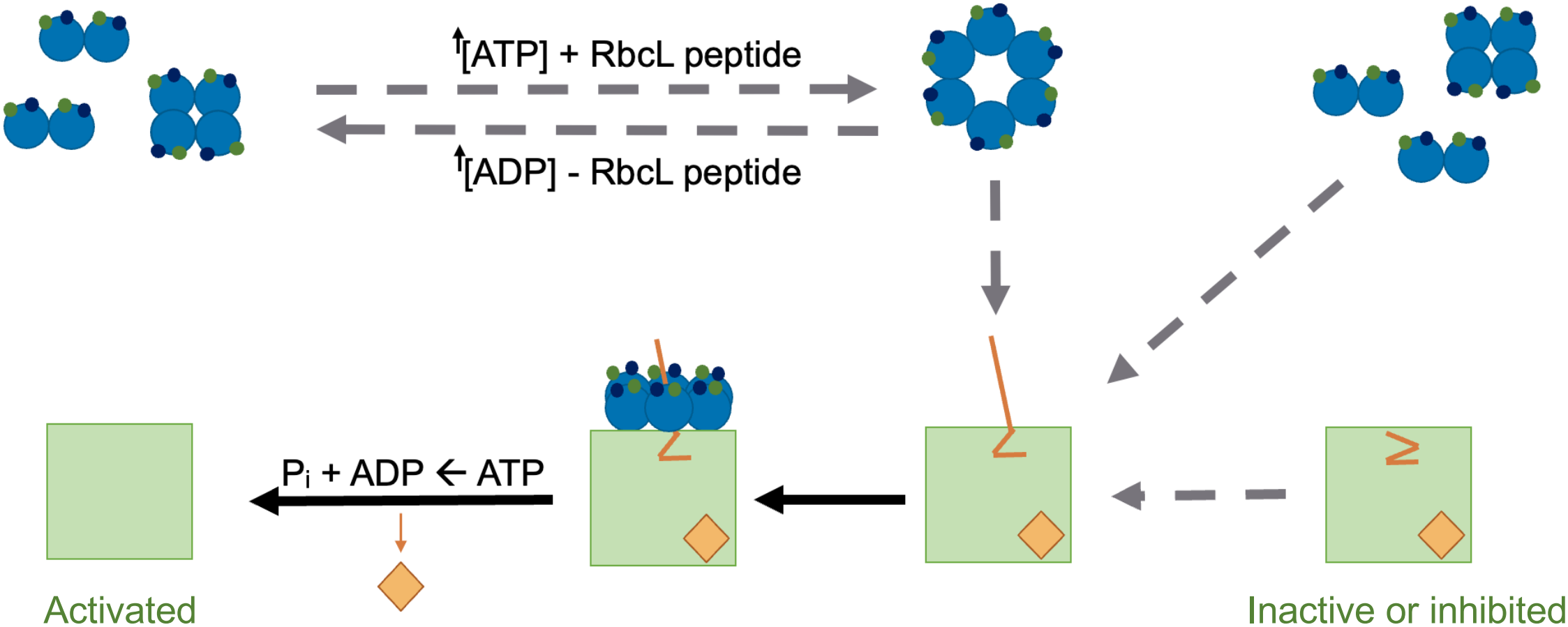
Proposed model of spinach Rca assembly dynamics and Rubisco activation. Dashed arrows indicate hypothetical pathways of substrate recognition and assembly. Blue, green, and dark blue circles represent the Rca ATPase core, NTD, and CTD, respectively. Light green squares represent Rubisco, orange lines represent the N-terminal RbcL segment, and orange diamonds represent inhibitory sugar phosphates.

Rubisco recognition may occur through the direct association of a preassembled Rca hexamer or initial association of smaller oligomeric intermediates followed by the recruitment of additional Rca subunits. Both proposed pathways converge on the formation of a functional hexameric complex that engages the N-terminal segment of the RbcL through it central pore, facilitating ATP-dependent remodeling and the release of inhibitory sugar phosphates. Although the precise sequence of assembly and substrate recognition remains unresolved, the dynamic oligomeric organization of Rca may provide a regulatory mechanism coupling nucleotide availability and substrate recognition to Rubisco activation.

## CONCLUSION

Spinach Rca hexamerizes through its AAA+ ATPase module, whereas its terminal domains loosen the oligomeric ensemble and an N-terminal RbcL peptide nucleotide-dependently tightens it. These results reframe plant Rca polydispersity as substrate-responsive and point to N-terminal RbcL engagement as the step at which a Rubisco-Rca complex is most readily captured for structural analysis.

## ACKNOWLEDGMENTS

We thank Dr. Chloe Truong for assistance with protein purification and characterization, Dr. Xu Wang (Arizona State University, ASU) for partial support of protein chromatography instrument, and David Lowry (ASU, Eyring Materials Center, EMC) for electron microscopy assistance. The NVIDIA GPU Program provided GPU support to P.-L.C. We acknowledge the use of a Titan Krios G2 transmission electron microscope (TEM) supported by the National Science Foundation (NSF MRI 1531991) and a Selectris X imaging filter and a Falcon 4i direct electron detector (DED) supported by the National Institute of Health (NIH) Shared Instrumentation Grant (SIG; 1S10OD036204-01) at the EMC. This work was supported by the U.S. Department of Energy (DOE), Office of Sciences, Basic Energy Sciences (Photosynthetic Systems), under award DE-SC0002423 to R.M.W. and P.-L.C.

## AUTHOR CONTRIBUTIONS

K.D., K.W., B.B., and P.J.-S. prepared protein samples and characterized them biochemically. T.-F.C. performed and analyzed the ATPase assays. K.D. and N.H. performed and analyzed the mass photometry measurements. K.D. performed the circular dichroism simulations and data analysis. K.D., B.B., and D.W. collected the electron microscopy data. K.D. and B.B. performed the single-particle image analysis, and P.-L.C. analyzed the electron crystallographic data. K.D., B.B., and P.-L.C. analyzed the data and prepared figures. K.D. and P.-L.C. wrote the manuscript with input from all authors. R.M.W. and P.-L.C. conceived the project and designed the experiments.

## DATA AVAILABILITY

Cryo-EM density maps (MRC format) reconstructed, along with their half-maps, in this study were deposited in the Electron Microscopy Data Bank (EMDB) under accession numbers EMD-90713. All the data are available in the EMDB or from the corresponding author upon request.

## MATERIALS AND METHODS

### Multiple sequence alignment

Multiple Rca sequences between different species were aligned using ClustalW (version 2.0).^76^ The UniProt accession codes of spinach Rca (*Spinacia oleracea*) are P10871 (long form) and P10871-2 (short form) with the numbering starting with residue 59, where the mature enzyme without a chloroplast transit peptide. Rca sequences from *Oryza sativa* subsp. japonica (P93431 and P93431-2), *Arabidopsis thaliana* (P10896 and P10896-2), *Nicotiana tabacum* (Q40460), and *Nostoc* sp. PCC7120 (P58555) were used for the comparisons.

### Plasmid design

The pHUE vectors were utilized to insert the full-length α isoform (residue 1-414; *So*αRca), β isoform (residue 1-377; *So*βRca), and AAA+ domain (residue 66-359) of spinach Rca (*Spinacia oleracea*). The vectors were designed to affix a hexahistidine-tagged ubiquitin fusion protein to the N-terminus of the target gene. The complete *So*αRca and AAA+ domain (*So*Rca^66–359^) inserts were produced through polymerase chain reaction (PCR) amplifications and from separate pET28(a+) plasmids containing the respective genes. The insertions were incorporated into the vector utilizing SacII and NocI restriction sites, and the sequence was verified at the DNA Shared Resource Facility at Arizona State University (ASU).

### Overexpression and purification of *So*βRca and its variants

pHUE-*So*βRca or pHUE-*So*Rca^66–359^ construct was transformed into chemically competent *Escherichia coli* BL21 (DE3) cells and selected on 100 μg/mL ampicillin LB agar plates. A colony from the plate was placed in 40 mL LB with 100 μg/mL ampicillin for 12 hours at 37°C and 250 rpm. 30 mL of starter culture was split and used to inoculate 6-L liquid TB media with 100 μg/mL ampicillin. Cultures were grown at 37°C and shaken at 250 rpm until an optical density at 600 nm (OD_600_) reached 0.6 prior to induction with 0.1 mM isopropyl β-D-1-thiogalactopyranoside (IPTG). After induction, cultures were grown at 25°C and shaken at 200 rpm for 7 hours. Cells were harvested by centrifugation at 13,000×*g* for 10 minutes at 4°C and were subsequently stored at -80°C.

A cell pellet was resuspended in a buffer solution of 25 mM Tris-HCl (pH 8.0), 10 mM imidazole, 150 mM NaCl, 0.1 mM ethylenediaminetetraacetic acid (EDTA), 0.5 mM ADP, 1 mM dithiothreitol (DTT), and 30% (w/v) glycerol at a ratio of 3 mL per gram of pellet. The resuspended mixture was supplemented with one cOmplete protease inhibitor cocktail tablet (Roche, Vienna, Austria) and sonicated on ice for 6 minutes total with 1-second on and 3-second off pulse at 35% amplitude. The lysate was then centrifuged at 31,500×*g* at 4°C for 40 minutes. The supernatant was loaded onto a HisTrap HP nickel-nitriloacetic acid (Ni-NTA) column (GE Healthcare, Chicago, IL) equilibrated with 10× column-volume (CV) equilibration buffer (25 mM Tris-HCl (pH 8.0), 150 mM NaCl, 10 mM imidazole, 1 mM DTT, and 0.5 mM ADP). Non-specific bound proteins were washed off with 5× CV of equilibration buffer supplemented with increasing imidazole concentrations, from 50 to 100 mM. The final product was eluted at 300 mM imidazole, which was subsequently dialyzed against 1-L buffer (25 mM Tris-HCl (pH 8.0), 40 mM NaCl, 0.1 mM EDTA, 1 mM DTT, and 0.5 mM ADP) at 4°C for 16 hours along with deubiquitylating (DUB) enzyme, USP45 (0.175 mg/mL final concentration). The dialyzed sample was loaded onto a HisTrap Ni-NTA column, and the flow-through sample was collected and loaded onto a Hi-Trap Q HP anionic exchange column (GE Healthcare, Chicago, IL) in a buffer of 25 mM Tris-HCl (pH 8.0), 40 mM NaCl, 1 mM DTT, and 0.5 mM ADP. The protein was eluted at 250 mM NaCl. The buffer was subsequently exchanged to 25 mM HEPES-NaOH (pH 7.5), 150 mM NaCl, 1 mM MgCl_2_, and 1 mM ADP through dialysis. The final sample was flash-frozen with 10% (v/v) glycerol in liquid nitrogen and stored at -80°C.

### Spinach Rubisco purification

Fresh spinach leaves were stored in the dark at 4°C for 24 hours before purification. 150 g of spinach leaves were blended in 15-second bursts with 120 mL buffer of 50 mM Tris-Cl (pH 7.6), 0.2 mM EDTA, one protease inhibitor tablet (cOmplete, EDTA-free; Roche, Vienna, Austria), 1.2 mL 100 mM phenylmethylsulfonyl fluoride (PMSF), and 2.4 g (2% (w/v)) polyvinylpolypyrrolidone (PVPP), until homogeneity was achieved. The homogenate was filtered through 2 layers of pre-wet miracloth before centrifugation at 21,000×*g* for 30 minutes at 4°C. The supernatant was precipitated with saturated ammonium sulfate and centrifuged at 21,000×*g* for 30 minutes at 4°C to form a pellet, which was resuspended in a buffer of 25 mM Tris-HCl (pH 7.6), and 0.1 mM EDTA. The solution was loaded onto a PD-10 desalting column (GE Healthcare, Chicago, IL), and the elute was subsequently loaded onto a HiTrap Q HP column (GE Healthcare, Chicago, IL) with a step gradient of 100 mM to 500 mM KCl, where the sample was collected at 300 mM KCl. Pooled fractions were filtered (0.22 μm) and concentrated before separation over a Superose 6 Increase 10/300 GL column (GE Healthcare, Chicago, IL) in a buffer of 25 mM Tris-HCl (pH 7.6), 150 mM KCl, and 0.1 mM EDTA. Purified proteins were flash-frozen into liquid nitrogen and stored at -80°C with 10% (v/v) glycerol.

### Analytical size-exclusion chromatography (SEC)

For each condition, 300 μL of the Rca sample was loaded onto a Superose 6 Increase 10/300 column (Cytiva, Marlborough, MA) and eluted with 25 mM HEPES-NaOH (pH 7.5), 150 mM NaCl, and 1 mM MgCl_2_ with 0.1 mM varied nucleotide molar ratios (ADP:ATPγS in 6:0, 5:1, 4:2, 3:3, 2:4, 1:5, and 0:6) at 4°C. The analyzed samples were all prepared in the monomer concentration of 32 μM before loading into the size-exclusion column. The samples with the RbcL fragment were mixed with the Rca hexamer in a molar ratio of 1.2:1. The resulting profile of each condition was plotted to normalize against individual areas under the curve (AUC).

All processing was conducted using Python (version 3.9.16) and SciPy (version 1.10.1). Chromatograms were baseline-corrected using the median absorbance between 11.0 and 12.5 mL and normalized to their respective AUC between 12.5 and 18.4 mL. Absorbance-weighted mean elution volumes were calculated by first-moment analysis using trapezoidal numerical integration.^77^ Relative oligomeric populations were estimated by calibration-constrained Gaussian peak deconvolution, assuming dimeric, tetrameric, hexameric, and dodecameric assemblies. The integrated areas of individual Gaussian components were divided by their respective numbers of Rca subunits and normalized to estimate relative particle fractions.

### Assembly of spinach Rubisco and *So*βRca

5 μM purified Rubisco was mixed with 1 mM RuBP prior assembled with *So*βRca. In the presence of 2 mM ATPγS, 12 μM monomeric *So*βRca was assembled with purified Rubisco in 50 μL reaction buffer of 20 mM HEPES-NaOH (pH 7.5), 50 mM NaCl, and 10 mM MgCl_2_.

### Negative-stain electron microscopy

General procedure of sample preparation for negative-stain electron microscopy (EM) was followed by Ohi et al. (2004).^78^ A continuous-carbon-film-coated 400-mesh copper EM grid (CF400-CU; Ted Pella, Redding, CA) were glow-discharged at 15 mA for 1 minute using a Pelco easiGlow glow discharge system (Ted Pella, Redding, CA) to render the carbon film hydrophilic and improve sample adhesion. 3.5-μL 35 nM protein sample was applied on the grid and stained with 2% (w/v) uranyl acetate or 0.75% (w/v) uranyl formate.

Negatively stained *So*Rca^66–359^ was imaged under a Philips CM12 transmission electron microscope (TEM) at an accelerating voltage of 80 keV with a side-mounted CCD camera (Model 791, Gatan, Pleasanton, CA). The imaging condition was set to a defocus of -1.6 μm and a magnification of 57,000×, corresponding to a pixel size of 1.03 Å/pixel at the specimen.

Negatively stained grid specimen of the *So*Rubisco-βRca complex assembly was imaged under a Thermo Fisher Talos L120C TEM (Thermo Fisher, Waltham, MA) at an accelerating voltage of 120 kV with a Ceta-S CMOS camera with a fiber optic coupled scintillator (Thermo Fisher, Waltham, MA). The imaging condition was set to a defocus of -1.5 μm and a magnification of 92,000×, corresponding to a pixel size of 1.5217 Å/pixel at the specimen level. Images were acquired under low-dose conditions to minimize radiation damage to the samples.

### Circular dichroism spectroscopy

Purified Rca samples were buffer exchanged on a Superose 6 Increase 10/300 GL column (Cytiva, Marlborough, MA) to a buffer of 50 mM phosphate (pH 7.2), 1 mM MgSO_4_, and 0.1 mM ATPγS and concentrated to a final concentration of 0.121 mg/mL to 0.226 mg/mL. Circular dichroism (CD) spectra at a wavelength range of 180 nm – 260 nm were collected using a Jasco J-815 circular dichroism spectropolarimeter (Jasco, Easton, MD) at a scan rate of 50 nm/min, a bandwidth of 2 nm, a data pitch of 0.5 nm, and response time of 1 second with 3 accumulations, in a 1 mm cuvette at 25°C.

Simulation of CD spectra of AlphaFold3-predicted coordinates were calculated using SESCA (version 0.97).^79^ Secondary structure compositions were estimated using the Bayesian inference module of SESCA with the DS-dT basis set, which accounts for uncertainties in spectral scaling and non-secondary structure contributions to the CD signal.^79,80^ For the AlphaFold3-predicted monomeric and hexameric models, secondary structure compositions were determined directly from atomic coordinates using the dihedral-based segment identification and classification (DISICL) algorithm implemented in SESCA. The resulting secondary structure fractions were grouped into helical, strand, and other conformations according to the DS-dT classification scheme and expressed as percentages.^81^

### Mass photometry

5 μM purified Rubisco was mixed with 1 mM RuBP prior assembled with *So*βRca. In the presence of 2 mM ATPγS, 12 μM monomeric *So*βRca was assembled with Rubisco in 50 μL reaction buffer of 20 mM HEPES-NaOH (pH 7.5), 10 mM MgCl_2_, and 50 mM NaCl. The sample was diluted such that the measurement fell within the dynamic range of the instrument. 2 μL of sample was used for each measurement. Measurements were conducted on a Refeyn OneMP mass photometer (Refeyn, Oxford, UK) using AcquireMP software (version 2022 R1) over a 30 second period.

### ATPase activity assay

Steady-state ATP hydrolysis was measured by colorimetric detection of released inorganic phosphate (Pi) with BIOMOL Green reagent (Enzo Life Sciences, Farmingdale, NY). Reactions contained 25 mM HEPES-NaOH (pH 7.5), 250 mM KCl, 5 mM MgCl_2_, 1 mM ATP, and *So*βRca at 2.65 or 5.31 μM hexamer, with or without *So*RbcL^1–35^ peptide (4.05 kDa) at a peptide:hexamer ratio of 1.2:1. *So*βRca was preincubated peptide in reaction buffer before reactions were started by adding ATP. The ATPase activities were measured at 37°C, room temperature, and 4°C for reaction durations of 11, 12, and 15 minutes, respectively.

### Production of the peptide variants of spinach Rubisco large subunit (RbcL)

Two spinach RbcL fragments were synthesized from the N-terminus for 28 and 35 residues long (MSPQTETKASVEFKAGVKDYKLTYYTPE and MSPQTETKASVEFKAGVKDYKLTYYTPEYETLDTD), respectively (GenScript, Piscataway, NJ).

### Cryo-EM sample preparation and image data collection

5 μL of monomeric *So*Rca^66–359^ concentrations of 1, 10, 22, 32, and 64 μM (10 mM HEPES (pH 7.5), 150 mM NaCl, 5 mM MnCl_2_, and 2 mM ATPγS) were deposited on a glow-discharged C-Flat holey carbon-coated copper grid (2.0/1.0, 300 mesh; Electron Microscopy Sciences (EMS), Morgantown, PA) for plunge freezing using a Vitrobot automatic plunge freezer (Thermo Fisher) with a blotting time of 6 seconds, a waiting time of 1 second, and a blot force of +3 under 100% humidity.

Cryogenic *So*Rca^66–359^ image data was collected using a G2 Titan Krios TEM (Thermo Fisher/FEI, Hillsborough, OR) at an accelerating voltage of 300 keV. Electron scattering was recorded by a Gatan K2 Summit direct electron detector (DED) camera (Gatan, Pleasanton, CA). A nominal magnification was set to correspond a physical pixel size of 1.325 Å/pixel at the specimen level. The data was collected in counting mode at a counted rate calibrated to 8 e^-^/pixel/second. Details of the cryo-EM imaging conditions are summarized in **Supplementary Table 9**.

For the full-length *So*βRca, a C-Flat holey carbon-coated copper grid (1.2/1.3, 300 mesh; Protochips, Morrisville, NC) was glow-discharged with a PELCO easiGlow unit (Ted Pella, Redding, CA) at 15 mA for 15 seconds. 60 μM monomeric sample in 25 mM HEPES (pH 7.5), 1 mM MgCl_2_, 150 mM NaCl, and 2 mM ATPγS was cross-linked using 0.125% glutaraldehyde. 3 μL of assembled sample was applied on the EM grid, and excess solution was blotted away for approximately 6 seconds prior to manually plunging into liquid ethane. Frozen grids were imaged using a G2 Titan Krios TEM (Thermo Fisher/FEI, Hillsborough, OR) equipped with a Falcon 4i DED camera and a Selectris X energy filter (Thermo Fisher Scientific). A pixel size of 0.7341 Å/pixel at the specimen level was used. The defocus was set to -2.5 to -0.5 μm, and the exposure time was 2.99 seconds, accumulating to a dosage of 33.7 e^-^/Å^2^. The energy slit was set to 10 eV. The procedure of low-dose imaging was automated using EPU software (Thermo Fisher Scientific).

### Image processing

For negatively stained *So*Rca^66–359^ samples, SPIDER software (version 26.06) was used for image processing. The particles were first manually selected, and their aligned averages were subsequently served as a template for automated particle picking. A total of 17,712 particles were identified and windowed. The two-dimensional (2D) class averages were generated using *k* = 50 (**Supplementary Fig. S5**).

For data of one-dimensional (1D) arrays of cryogenic *So*Rca^66–359^, the image processing was generally conducted using Relion (version 5.0.0-commit-3d6c20).^82^ Contrast transfer function (CTF) parameters were estimated using CTFFIND (version 4.1.13).^83^ Arrays were manually traced along their long axis, and segments were extracted with a box size of 512 pixels (678.4 Å; 86.4% overlap between adjacent segments). The resulting 152 segments were subjected to reference-free 2D alignment to generate an average of the 1D array segment.

For *So*Rca^66–359^ 2D crystal, images were generally processed with the FOCUS software^84^, which is automated workflow built on the MRC image-processing package.^85^ The defocus and astigmatism of the images were estimated using CTFFIND (version 4.1.13).^83^ Each crystal lattice was computationally unbent to correct local distortions of the lattice. Lattice parameters were determined as *a* = 115.0 Å, *b* = 115.0 Å, and γ = 120°. The plane group symmetry was assessed using ALLSPACE program^63^, and the data were most consistent with *p*6 symmetry (phase residual 35.7°). With *p*6 symmetry imposed, data from two independent crystal images were merged. The merged data was generated with a phase residual of 45.3° at 4.5 Å resolution. Phase residuals by resolution ranges are listed in **Supplementary Table 2**.

For cryogenic full-length *So*βRca, 9,345 images were collected and generally processed using cryoSPARC (version 4.7.1).^86^ Motion correction was performed using the ‘Patch motion correction’, and the defocus parameters were estimated using the ‘Patch CTF estimation’. After image curation, particle selection, and 2D classification, 103,618 particles were initially used for *ab initio* 3D map generation. The map was then refined against experimental particle images using homogeneous refinement with *C*6 marginalization symmetry relaxation method. Resolution was determined using the golden standard Fourier-shell correlation (FSC) method at a cutoff of 0.143.^87^ The simulated AlphaFold3 model was docked into the density with a contour of 0.0205 using UCSF ChimeraX (version 1.12)^88^ with a map-model cross-correlation coefficient of 0.7428. The data statistics and processing flowchart are provided in **Supplementary Table 5** and **Supplementary Fig. S8**.

For negatively stained *So*Rubisco-βRca, 194 images were collected and generally processed using cryoSPARC (version 5.0.6). 16,677 particles were selected to generate 2D class averages using *k* = 50 shown in **Supplementary Fig. S11b**.

## REFERENCES

1. Andersson, I. Catalysis and regulation in Rubisco. J. Exp. Bot. 59, 1555–1568 (2008).

2. Erb, T. J. & Zarzycki, J. A short history of RubisCO: the rise and fall (?) of Nature’s predominant CO2 fixing enzyme. Curr. Opin. Biotechnol. 49, 100–107 (2018).

3. Stec, B. Structural mechanism of RuBisCO activation by carbamylation of the active site lysine. Proc. Natl. Acad. Sci. U. S. A. 109, 18785–18790 (2012).

4. Pearce, F. G. & Andrews, T. J. The relationship between side reactions and slow inhibition of ribulose-bisphosphate carboxylase revealed by a loop 6 mutant of the tobacco enzyme. J. Biol. Chem. 278, 32526–32536 (2003).

5. Mueller-Cajar, O. The Diverse AAA+ Machines that Repair Inhibited Rubisco Active Sites. Front Mol Biosci 4, 31 (2017).

6. Parry, M. A. J., Keys, A. J., Madgwick, P. J., Carmo-Silva, A. E. & Andralojc, P. J. Rubisco regulation: a role for inhibitors. J. Exp. Bot. 59, 1569–1580 (2008).

7. Bhat, J. Y., Thieulin-Pardo, G., Hartl, F. U. & Hayer-Hartl, M. Rubisco Activases: AAA+ Chaperones Adapted to Enzyme Repair. Front Mol Biosci 4, 20 (2017).

8. Bar-On, Y. M. & Milo, R. The global mass and average rate of rubisco. Proc. Natl. Acad. Sci. U. S. A. 116, 4738–4743 (2019).

9. Houtz, R. L., Magnani, R., Nayak, N. R. & Dirk, L. M. A. Co- and post-translational modifications in Rubisco: unanswered questions. J. Exp. Bot. 59, 1635–1645 (2008).

10. Neuwald, A. F., Aravind, L., Spouge, J. L. & Koonin, E. V. AAA+: A class of chaperone-like ATPases associated with the assembly, operation, and disassembly of protein complexes. Genome Res. 9, 27–43 (1999).

11. Snider, J. & Houry, W. A. AAA+ proteins: diversity in function, similarity in structure. Biochem. Soc. Trans. 36, 72–77 (2008).

12. Iyer, L. M., Leipe, D. D., Koonin, E. V. & Aravind, L. Evolutionary history and higher order classification of AAA+ ATPases. J. Struct. Biol. 146, 11–31 (2004).

13. Portis, A. R., Jr. Rubisco activase - Rubisco’s catalytic chaperone. Photosynth. Res. 75, 11–27 (2003).

14. Crafts-Brandner, S. J. & Salvucci, M. E. Rubisco activase constrains the photosynthetic potential of leaves at high temperature and CO2. Proc. Natl. Acad. Sci. U. S. A. 97, 13430–13435 (2000).

15. Kurek, I. et al. Enhanced Thermostability of Arabidopsis Rubisco activase improves photosynthesis and growth rates under moderate heat stress. Plant Cell 19, 3230–3241 (2007).

16. Stotz, M. et al. Structure of green-type Rubisco activase from tobacco. Nat. Struct. Mol. Biol. 18, 1366–1370 (2011).

17. Hasse, D., Larsson, A. M. & Andersson, I. Structure of *Arabidopsis thaliana* Rubisco activase. Acta Crystallogr. D Biol. Crystallogr. 71, 800–808 (2015).

18. Nagarajan, R. & Gill, K. S. Evolution of Rubisco activase gene in plants. Plant Mol. Biol. 96, 69–87 (2018).

19. Ng, J., Guo, Z. & Mueller-Cajar, O. Rubisco activase requires residues in the large subunit N terminus to remodel inhibited plant Rubisco. J. Biol. Chem. 295, 16427–16435 (2020).

20. van de Loo, F. J. & Salvucci, M. E. Activation of ribulose-1,5-biphosphate carboxylase/oxygenase (Rubisco) involves Rubisco activase Trp16. Biochemistry 35, 8143–8148 (1996).

21. Shivhare, D., Ng, J., Tsai, Y.-C. C. & Mueller-Cajar, O. Probing the rice Rubisco-Rubisco activase interaction via subunit heterooligomerization. Proc. Natl. Acad. Sci. U. S. A. 116, 24041–24048 (2019).

22. Henderson, J. N., Kuriata, A. M., Fromme, R., Salvucci, M. E. & Wachter, R. M. Atomic resolution x-ray structure of the substrate recognition domain of higher plant ribulose-bisphosphate carboxylase/oxygenase (Rubisco) activase. J. Biol. Chem. 286, 35683–35688 (2011).

23. Salvucci, M. E., van de Loo, F. J. & Stecher, D. Two isoforms of Rubisco activase in cotton, the products of separate genes not alternative splicing. Planta 216, 736–744 (2003).

24. Werneke, J. M., Chatfield, J. M. & Ogren, W. L. Alternative mRNA splicing generates the two ribulosebisphosphate carboxylase/oxygenase activase polypeptides in spinach and Arabidopsis. Plant Cell 1, 815–825 (1989).

25. Rundle, S. J. & Zielinski, R. E. Organization and expression of two tandemly oriented genes encoding ribulosebisphosphate carboxylase/oxygenase activase in barley. J. Biol. Chem. 266, 4677– 4685 (1991).

26. To, K. Y., Suen, D. F. & Chen, S. C. Molecular characterization of ribulose-1,5-bisphosphate carboxylase/oxygenase activase in rice leaves. Planta 209, 66–76 (1999).

27. Werneke, J. M., Zielinski, R. E. & Ogren, W. L. Structure and expression of spinach leaf cDNA encoding ribulosebisphosphate carboxylase/oxygenase activase. Proc. Natl. Acad. Sci. U. S. A. 85, 787–791 (1988).

28. Zhang, N. & Portis, A. R., Jr. Mechanism of light regulation of Rubisco: a specific role for the larger Rubisco activase isoform involving reductive activation by thioredoxin-f. Proc. Natl. Acad. Sci. U. S. A. 96, 9438–9443 (1999).

29. Scafaro, A. P. et al. A single point mutation in the C-terminal extension of wheat Rubisco activase dramatically reduces ADP inhibition via enhanced ATP binding affinity. J. Biol. Chem. 294, 17931– 17940 (2019).

30. Blayney, M. J., Whitney, S. M. & Beck, J. L. NanoESI mass spectrometry of Rubisco and Rubisco activase structures and their interactions with nucleotides and sugar phosphates. J. Am. Soc. Mass Spectrom. 22, 1588–1601 (2011).

31. Chakraborty, M. et al. Protein oligomerization monitored by fluorescence fluctuation spectroscopy: self-assembly of rubisco activase. Biophys. J. 103, 949–958 (2012).

32. Henderson, J. N., Hazra, S., Dunkle, A. M., Salvucci, M. E. & Wachter, R. M. Biophysical characterization of higher plant Rubisco activase. Biochim. Biophys. Acta 1834, 87–97 (2013).

33. Wang, Z. Y., Ramage, R. T. & Portis, A. R., Jr. Mg2+ and ATP or adenosine 5’-[gamma-thio]-triphosphate (ATP gamma S) enhances intrinsic fluorescence and induces aggregation which increases the activity of spinach Rubisco activase. Biochim. Biophys. Acta 1202, 47–55 (1993).

34. Barta, C., Dunkle, A. M., Wachter, R. M. & Salvucci, M. E. Structural changes associated with the acute thermal instability of Rubisco activase. Arch. Biochem. Biophys. 499, 17–25 (2010).

35. Salvucci, M. E. Subunit interactions of Rubisco activase: polyethylene glycol promotes self-association, stimulates ATPase and activation activities, and enhances interactions with Rubisco. Arch. Biochem. Biophys. 298, 688–696 (1992).

36. Li, C., Wang, D. & Portis, A. R., Jr. Identification of critical arginine residues in the functioning of Rubisco activase. Arch. Biochem. Biophys. 450, 176–182 (2006).

37. Peterson-Forbrook, D. S. et al. Nucleotide Dependence of Subunit Rearrangements in Short-Form Rubisco Activase from Spinach. Biochemistry 56, 4906–4921 (2017).

38. Keown, J. R. & Pearce, F. G. Characterization of spinach ribulose-1,5-bisphosphate carboxylase/oxygenase activase isoforms reveals hexameric assemblies with increased thermal stability. Biochem. J 464, 413–423 (2014).

39. Keown, J. R., Griffin, M. D. W., Mertens, H. D. T. & Pearce, F. G. Small oligomers of ribulose-bisphosphate carboxylase/oxygenase (Rubisco) activase are required for biological activity. J. Biol. Chem. 288, 20607–20615 (2013).

40. Kuriata, A. M. et al. ATP and magnesium promote cotton short-form ribulose-1,5-bisphosphate carboxylase/oxygenase (Rubisco) activase hexamer formation at low micromolar concentrations. Biochemistry 53, 7232–7246 (2014).

41. Flecken, M. et al. Dual Functions of a Rubisco Activase in Metabolic Repair and Recruitment to Carboxysomes. Cell 183, 457–473.e20 (2020).

42. Wang, J. et al. Nucleotide-dependent conformational changes in a protease-associated ATPase HsIU. Structure 9, 1107–1116 (2001).

43. Babst, M., Wendland, B., Estepa, E. J. & Emr, S. D. The Vps4p AAA ATPase regulates membrane association of a Vps protein complex required for normal endosome function. EMBO J. 17, 2982– 2993 (1998).

44. Fodje, M. N. et al. Interplay between an AAA module and an integrin I domain may regulate the function of magnesium chelatase. J. Mol. Biol. 311, 111–122 (2001).

45. Kress, W., Mutschler, H. & Weber-Ban, E. Assembly pathway of an AAA+ protein: tracking ClpA and ClpAP complex formation in real time. Biochemistry 46, 6183–6193 (2007).

46. Hazra, S., Henderson, J. N., Liles, K., Hilton, M. T. & Wachter, R. M. Regulation of ribulose-1,5-bisphosphate carboxylase/oxygenase (rubisco) activase: product inhibition, cooperativity, and magnesium activation. J. Biol. Chem. 290, 24222–24236 (2015).

47. Serban, A. J., Breen, I. L., Bui, H. Q., Levitus, M. & Wachter, R. M. Assembly-disassembly is coupled to the ATPase cycle of tobacco Rubisco activase. J. Biol. Chem. 293, 19451–19465 (2018).

48. Bhat, J. Y. et al. Mechanism of Enzyme Repair by the AAA+ Chaperone Rubisco Activase. Mol. Cell 67, 744–756.e6 (2017).

49. Portis, A. R., Jr, Li, C., Wang, D. & Salvucci, M. E. Regulation of Rubisco activase and its interaction with Rubisco. J. Exp. Bot. 59, 1597–1604 (2008).

50. Waheeda, K., Kitchel, H., Wang, Q. & Chiu, P.-L. Molecular mechanism of Rubisco activase: Dynamic assembly and Rubisco remodeling. Front Mol Biosci 10, 1125922 (2023).

51. Mueller-Cajar, O. et al. Structure and function of the AAA+ protein CbbX, a red-type Rubisco activase. Nature 479, 194–199 (2011).

52. Li, C., Salvucci, M. E. & Portis, A. R., Jr. Two residues of rubisco activase involved in recognition of the Rubisco substrate. J. Biol. Chem. 280, 24864–24869 (2005).

53. Snider, J., Thibault, G. & Houry, W. A. The AAA+ superfamily of functionally diverse proteins. Genome Biol. 9, 216 (2008).

54. Ryan, P. et al. The small RbcS-like domains of the β-carboxysome structural protein CcmM bind RubisCO at a site distinct from that binding the RbcS subunit. J. Biol. Chem. 294, 2593–2603 (2019).

55. Wang, H. et al. Rubisco condensate formation by CcmM in β-carboxysome biogenesis. Nature 566, 131–135 (2019).

56. Abramson, J. et al. Accurate structure prediction of biomolecular interactions with AlphaFold 3. Nature 630, 493–500 (2024).

57. Salvucci, M. E., Werneke, J. M., Ogren, W. L. & Portis, A. R. Purification and species distribution of rubisco activase. Plant Physiol. 84, 930–936 (1987).

58. Tsai, Y.-C. C., Lapina, M. C., Bhushan, S. & Mueller-Cajar, O. Identification and characterization of multiple rubisco activases in chemoautotrophic bacteria. Nat. Commun. 6, 8883 (2015).

59. Krissinel, E. & Henrick, K. Inference of macromolecular assemblies from crystalline state. J. Mol. Biol. 372, 774–797 (2007).

60. Vekilov, P. G. The two-step mechanism of nucleation of crystals in solution. Nanoscale 2, 2346– 2357 (2010).

61. D’Imprima, E. et al. Protein denaturation at the air-water interface and how to prevent it. Elife 8, (2019).

62. Gipson, B., Zeng, X. & Stahlberg, H. 2dx_merge: data management and merging for 2D crystal images. J. Struct. Biol. 160, 375–384 (2007).

63. Valpuesta, J. M., Carrascosa, J. L. & Henderson, R. Analysis of electron microscope images and electron diffraction patterns of thin crystals of phi 29 connectors in ice. J. Mol. Biol. 240, 281–287 (1994).

64. Larson, E. M., O’Brien, C. M., Zhu, G., Spreitzer, R. J. & Portis, A. R., Jr. Specificity for activase is changed by a Pro-89 to Arg substitution in the large subunit of ribulose-1,5-bisphosphate carboxylase/oxygenase. J. Biol. Chem. 272, 17033–17037 (1997).

65. Ott, C. M., Smith, B. D., Portis, A. R., Jr & Spreitzer, R. J. Activase region on chloroplast ribulose-1,5-bisphosphate carboxylase/oxygenase. Nonconservative substitution in the large subunit alters species specificity of protein interaction. J. Biol. Chem. 275, 26241–26244 (2000).

66. Salvucci, M. E., Portis, A. R., Jr & Ogren, W. L. A soluble chloroplast protein catalyzes ribulosebisphosphate carboxylase/oxygenase activation in vivo. Photosynth. Res. 7, 193–201 (1985).

67. Mueller-Cajar, O. & Whitney, S. M. Directing the evolution of Rubisco and Rubisco activase: first impressions of a new tool for photosynthesis research. Photosynth. Res. 98, 667–675 (2008).

68. Loganathan, N., Tsai, Y.-C. C. & Mueller-Cajar, O. Characterization of the heterooligomeric red-type rubisco activase from red algae. Proc. Natl. Acad. Sci. U. S. A. 113, 14019–14024 (2016).

69. Yoon, D.-K. et al. Transgenic rice overproducing Rubisco exhibits increased yields with improved nitrogen-use efficiency in an experimental paddy field. Nat. Food 1, 134–139 (2020).

70. Makino, A. & Sage, R. F. Temperature response of photosynthesis in transgenic rice transformed with “sense” or “antisense” rbcS. Plant Cell Physiol. 48, 1472–1483 (2007).

71. Wu, H. R., Li, L. B., Jing, Y. X. & Kuang, T. Y. Over-and anti-sense expressions of the large isoform of ribulose-1,5-bisphosphate carboxylase/oxygenase activase gene in Oryza sativa affect the photosynthetic capacity. Photosynthetica 45, 194–201 (2007).

72. Suzuki, Y., Miyamoto, T., Yoshizawa, R., Mae, T. & Makino, A. Rubisco content and photosynthesis of leaves at different positions in transgenic rice with an overexpression of RBCS. Plant Cell Environ. 32, 417–427 (2009).

73. Fukayama, H. et al. Overexpression of rubisco activase decreases the photosynthetic CO2 assimilation rate by reducing rubisco content in rice leaves. Plant Cell Physiol. 53, 976–986 (2012).

74. Manuel García-Ruiz, J. Nucleation of protein crystals. J. Struct. Biol. 142, 22–31 (2003).

75. Asherie, N. Protein crystallization and phase diagrams. Methods 34, 266–272 (2004).

76. Thompson, J. D., Gibson, T. J. & Higgins, D. G. Multiple sequence alignment using ClustalW and ClustalX. Curr. Protoc. Bioinformatics **Chapter 2**, Unit 2.3 (2002).

77. Barth, H. Chromatography fundamentals, part VI: The Gaussian distribution and moment analysis. LC GC N. Am. 269–273 (2019).

78. Ohi, M., Li, Y., Cheng, Y. & Walz, T. Negative Staining and Image Classification - Powerful Tools in Modern Electron Microscopy. Biol. Proced. Online 6, 23–34 (2004).

79. Nagy, G. & Grubmuller, H. Implementation of a Bayesian secondary structure estimation method for the SESCA circular dichroism analysis package. Comput. Phys. Commun. 266, 108022 (2021).

80. Nagy, G., Igaev, M., Jones, N. C., Hoffmann, S. V. & Grubmüller, H. SESCA: Predicting circular dichroism spectra from protein molecular structures. J. Chem. Theory Comput. 15, 5087–5102 (2019).

81. Nagy, G. & Oostenbrink, C. Dihedral-based segment identification and classification of biopolymers I: proteins. J. Chem. Inf. Model. 54, 266–277 (2014).

82. He, S. & Scheres, S. H. W. Helical reconstruction in RELION. J. Struct. Biol. 198, 163–176 (2017).

83. Rohou, A. & Grigorieff, N. CTFFIND4: Fast and accurate defocus estimation from electron micrographs. J. Struct. Biol. 192, 216–221 (2015).

84. Biyani, N. et al. Focus: The interface between data collection and data processing in cryo-EM. J. Struct. Biol. 198, 124–133 (2017).

85. Crowther, R. A., Henderson, R. & Smith, J. M. MRC image processing programs. J. Struct. Biol. 116, 9–16 (1996).

86. Punjani, A., Rubinstein, J. L., Fleet, D. J. & Brubaker, M. A. cryoSPARC: algorithms for rapid unsupervised cryo-EM structure determination. Nat. Methods 14, 290–296 (2017).

87. Scheres, S. H. W. & Chen, S. Prevention of overfitting in cryo-EM structure determination. Nat. Methods 9, 853–854 (2012).

88. Pettersen, E. F. et al. UCSF ChimeraX: Structure visualization for researchers, educators, and developers. Protein Sci. 30, 70–82 (2021).

