## Supplementary Figures and Tables for "Terminal-domain restraint and substrate-responsive polydispersity of spinach Rubisco activase"

```
SoRca(alpha) P10871       1 ------AENEEKNTDKWAHLAKDFSDDQLDIRRGKGMVDSLFQAPADAGTHVPIQSSFEYESQGLRKYDIDNMLGDFYIA 74
SoRca(beta)  P10871-2     1 ------AENEEKNTDKWAHLAKDFSDDQLDIRRGKGMVDSLFQAPADAGTHVPIQSSFEYESQGLRKYDIDNMLGDFYIA 74
OsRca(alpha) P93431       1 ---KELDEGKQTDQDRWKGLAYDISDDQQDITRGKGFVDSLFQAPTGDGTHEAVLSSYEYLSQGLRTYDFDNTMGGFYIA 77
OsRca(beta)  P93431-2     1 ---KELDEGKQTDQDRWKGLAYDISDDQQDITRGKGFVDSLFQAPTGDGTHEAVLSSYEYLSQGLRTYDFDNTMGGFYIA 77
AtRca(alpha) P10896       1 ----AVKEDKQTDGDRWRGLAYDTSDDQQDITRGKGMVDSVFQAPMGTGTHHAVLSSYEYVSQGLRQYNLDNMMDGFYIA 76
AtRca(beta)  P10896-2     1 ----AVKEDKQTDGDRWRGLAYDTSDDQQDITRGKGMVDSVFQAPMGTGTHHAVLSSYEYVSQGLRQYNLDNMMDGFYIA 76
NtRca        Q40460       1 AEQIDVDPKKQTDSDRWKGLVQDFSDDQQDITRGKGMVDSLFQAPTGTGTHHAVLQSYEYVSQGLRQYNLDNKLDGFYIA 80
NosRca       P58555       1 --------------------------------------------------------------------------MSYYIA 6
                                                                                                       .:***

                                                          |--WA--|
SoRca(alpha) P10871      75 PAFMDKLVVHITKNFLNLPNIKIPLILGVWGGKGQGKSFQCELVFAKLGINPIMMSAGELESGNAGEPAKLIRQRYREAA 154
SoRca(beta)  P10871-2    75 PAFMDKLVVHITKNFLNLPNIKIPLILGVWGGKGQGKSFQCELVFAKLGINPIMMSAGELESGNAGEPAKLIRQRYREAA 154
OsRca(alpha) P93431      78 PAFMDKLVVHISKNFMTLPNIKVPLILGIWGGKGQGKSFQCELVFAKMGINPIMMSAGELESGNAGEPAKLIRQRYREAA 157
OsRca(beta)  P93431-2    78 PAFMDKLVVHISKNFMTLPNIKVPLILGIWGGKGQGKSFQCELVFAKMGINPIMMSAGELESGNAGEPAKLIRQRYREAA 157
AtRca(alpha) P10896      77 PAFMDKLVVHITKNFLTLPNIKVPLILGIWGGKGQGKSFQCELVMAKMGINPIMMSAGELESGNAGEPAKLIRQRYREAA 156
AtRca(beta)  P10896-2    77 PAFMDKLVVHITKNFLTLPNIKVPLILGIWGGKGQGKSFQCELVMAKMGINPIMMSAGELESGNAGEPAKLIRQRYREAA 156
NtRca        Q40460      81 PAFMDKLVVHITKNFLKLPNIKVPLILGIWGGKGQGKSFQCELVFRKMGINPIMMSAGELESGNAGEPAKLIRQRYREAA 160
NosRca       P58555       7 PRFLDKLAVHITKNFLNIPGVRVPLILGIHGRKGEGKTFQCELAFEKMGIEVTLISGGELESPDAGDPARLIRLRYRETA 86
                            * *:***.***:***:.:*.:::*****: * **:**:*****.: *:**:  ::*.***** :**:**:*** ****:*

                                       |-WB|
SoRca(alpha) P10871     155 DLIA-KGKMCALFINDLEPGAGRMGGTTQYTVNNQMVNATLMNIADNPTNVQLPGMYNKQDNARVPIIVTGNDFSTLYAP 233
SoRca(beta)  P10871-2   155 DLIA-KGKMCALFINDLEPGAGRMGGTTQYTVNNQMVNATLMNIADNPTNVQLPGMYNKQDNARVPIIVTGNDFSTLYAP 233
OsRca(alpha) P93431     158 DIIK-KGKMCCLFINDLDAGAGRMGGTTQYTVNNQMVNATLMNIADNPTNVQLPGMYNKEDNPRVPIIVTGNDFSTLYAP 236
OsRca(beta)  P93431-2   158 DIIK-KGKMCCLFINDLDAGAGRMGGTTQYTVNNQMVNATLMNIADNPTNVQLPGMYNKEDNPRVPIIVTGNDFSTLYAP 236
AtRca(alpha) P10896     157 DLIK-KGKMCCLFINDLDAGAGRMGGTTQYTVNNQMVNATLMNIADNPTNVQLPGMYNKEENARVPIICTGNDFSTLYAP 235
AtRca(beta)  P10896-2   157 DLIK-KGKMCCLFINDLDAGAGRMGGTTQYTVNNQMVNATLMNIADNPTNVQLPGMYNKEENARVPIICTGNDFSTLYAP 235
NtRca        Q40460     161 EIIR-KGNMCCLFINDLDAGAGRMGGTTQYTVNNQMVNATLMNIADNPTNVQLPGMYNKQENARVPIIVTGNDFSTLYAP 239
NosRca       P58555      87 ELIKVRGKMCVLMINDLDAGAGRFDEGTQYTVNTQLVNATLMNIADNPTDVQLPGSYDSNPIRRVPIIVTGNDFSTLYAP 166
                            ::*  :*:** *:****: ****:.  ******.*:*************:***** *:.:   ***** ***********

                              R  R                                              |-SR-|
SoRca(alpha) P10871     234 LIRDGRMEKFYWAPTREDRIGVCTGIFKTDKVPAEHVVKLVDAFPGQSIDFFGALRARVYHDEVRKWVNSVGVDNVGKKL 313
SoRca(beta)  P10871-2   234 LIRDGRMEKFYWAPTREDRIGVCTGIFKTDKVPAEHVVKLVDAFPGQSIDFFGALRARVYHDEVRKWVNSVGVDNVGKKL 313
OsRca(alpha) P93431     237 LIRDGRMEKFYWAPTRDDRVGVCKGIFRTDNVPDEDIVKIVDSFPGQSIDFFGALRARVYDDEVRKWVSDTGVENIGKRL 316
OsRca(beta)  P93431-2   237 LIRDGRMEKFYWAPTRDDRVGVCKGIFRTDNVPDEDIVKIVDSFPGQSIDFFGALRARVYDDEVRKWVSDTGVENIGKRL 316
AtRca(alpha) P10896     236 LIRDGRMEKFYWAPTREDRIGVCKGIFRTDKIKDEDIVTLVDQFPGQSIDFFGALRARVYDDEVRKFVESLGVEKIGKRL 315
AtRca(beta)  P10896-2   236 LIRDGRMEKFYWAPTREDRIGVCKGIFRTDKIKDEDIVTLVDQFPGQSIDFFGALRARVYDDEVRKFVESLGVEKIGKRL 315
NtRca        Q40460     240 LIRDGRMEKFYWAPTREDRIGVCTGIFRTDNVPAEDVVKIVDNFPGQSIDFFGALRARVYDDEVRKWVSGTGIEKIGDKL 319
NosRca       P58555     167 LIRDGRMEKFYWEPNRDDKVGIVGGIFAEDGLSQREIEQLVDTFPKQSIDFFSALRSRIYDIQIRDFIHKVGFERISLRV 246
                            ************ *.*:*::*:  ***  * :  ..:  :** ** ******.***:*:*. ::*.::   *.:.:. ::

SoRca(alpha) P10871     314 VNSKDGPPVFEQPEMTLQKLMEYGNMLVQEQENVKRVQLADQYMSSAALGDANKDAIDRGTFFGKAAQQ---VSLPVAQG 390
SoRca(beta)  P10871-2   314 VNSKDGPPVFEQPEMTLQKLMEYGNMLVQEQENVKRVQLADQYMSSAALGDANKDAIDRGTFFG---------------- 377
OsRca(alpha) P93431     317 VNSREGPPEFEQPKMTIEKLMEYGYMLVKEQENVKRVQLAEQYLSEAALGDANSDAMKTGSFYGQGAQQ--AGNLPVPEG 394
OsRca(beta)  P93431-2   317 VNSREGPPEFEQPKMTIEKLMEYGYMLVKEQENVKRVQLAEQYLSEAALGDANSDAMKTGSFYGSAPSS----------- 385
AtRca(alpha) P10896     316 VNSREGPPVFEQPEMTYEKLMEYGNMLVMEQENVKRVQLAETYLSQAALGDANADAIGRGTFYGKGAQQ---VNLPVPEG 392
AtRca(beta)  P10896-2   316 VNSREGPPVFEQPEMTYEKLMEYGNMLVMEQENVKRVQLAETYLSQAALGDANADAIGRGTFYGKTEEK---EPSK---- 388
NtRca        Q40460     320 LNSFDGPPTFEQPKMTIEKLLEYGNMLVQEQENVKRVQLADKYLKEAALGDANADAINNGSFFAS--------------- 384
NosRca       P58555     247 VNSLEAPPEFKKPDFSLAHLIESGNLVLGEQQRVDNSQLVDEYNRLN-----------RGRGYQTAPPPEAPVIQPVNNS 315
                            :** :.** *::*.::  :*:* * ::: **:.*.. **.: *                *  :

SoRca(alpha) P10871     391 CTDPEA------------------------------KNYD---------------PTARSDDGSCTYNL----------- 414
SoRca(beta)  P10871-2       --------------------------------------------------------------------------------
OsRca(alpha) P93431     395 CTDPVA------------------------------KNFD---------------PTARSDDGSCLYTF----------- 418
OsRca(beta)  P93431-2       --------------------------------------------------------------------------------
AtRca(alpha) P10896     393 CTDPVA------------------------------ENFD---------------PTARSDDGTCVYNF----------- 416
AtRca(beta)  P10896-2       --------------------------------------------------------------------------------
NtRca        Q40460         --------------------------------------------------------------------------------
NosRca       P58555     316 SHKQKTSNTHLSLETQEQIRQILSQGHKITFEHVDARRFRTGSWQSCGTLHIDAESDAISTLEACLVDYDGEYVRMVGID 395

SoRca(alpha) P10871         -------------------
SoRca(beta)  P10871-2       -------------------
OsRca(alpha) P93431         -------------------
OsRca(beta)  P93431-2       -------------------
AtRca(alpha) P10896         -------------------
AtRca(beta)  P10896-2       -------------------
NtRca        Q40460         -------------------
NosRca       P58555     396 PKGKRRVVETIIQRPNGKN 414
```

**Supplementary Fig. 1 | Multiple sequence alignment of Rubisco activase (Rca) from plants and a cyanobacterium.** Sequences are from *Spinacia oleracea* (*So*Rca; α: P10871; β: P10871-2), *Oryza sativa* subsp. japonica (*Os*Rca; α: P93431; β: P93431-2), *Arabidopsis thaliana* (*At*Rca; α: P10896; β: P10896-2), *Nicotiana tabacum* (*Nt*Rca; Q40460), and *Nostoc* sp. PCC 7120 (*Nos*Rca; P58555). Grey highlights residues identical in all sequences, and yellow highlights residues identical in the higher-plant sequences only. Character color codes for *So*αRca: Green – NTD; orange – ATPase module; blue – CTD; and black – CTE. The consensus line uses Clustal notation: asterisk (*) - identical; colon (:) - strongly similar; and period (.) – weakly similar. Walker A and B, arginine fingers, and Sensor-2 motifs are labeled as ‘WA’, ‘WB’, ‘R’, and ‘SR’, respectively.

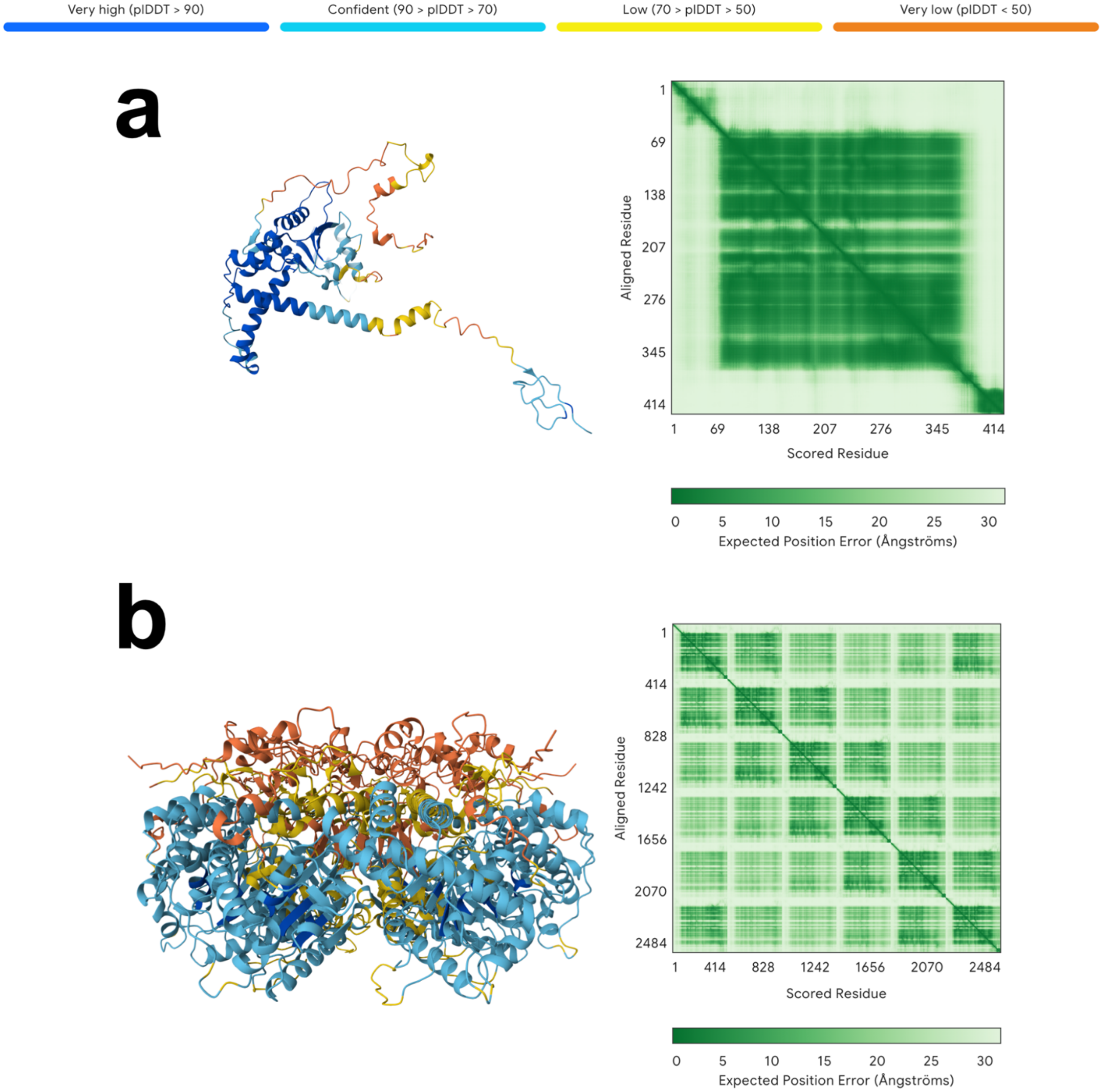


**Supplementary Fig. S2 | AlphaFold3 structural prediction of full-length *So*αRca monomer and hexamer.** **a,** Predicted structure of the SoαRca monomer (left), colored by per-residue confidence (pLDDT) with a color bar on the top. The predicted aligned error (PAE) plot (right) shows the expected position error (Å) of each scored residue when the prediction is aligned on each residue. **b,** Predicted homohexameric assembly of *So*αRca, colored by pLDDT as in **a**.

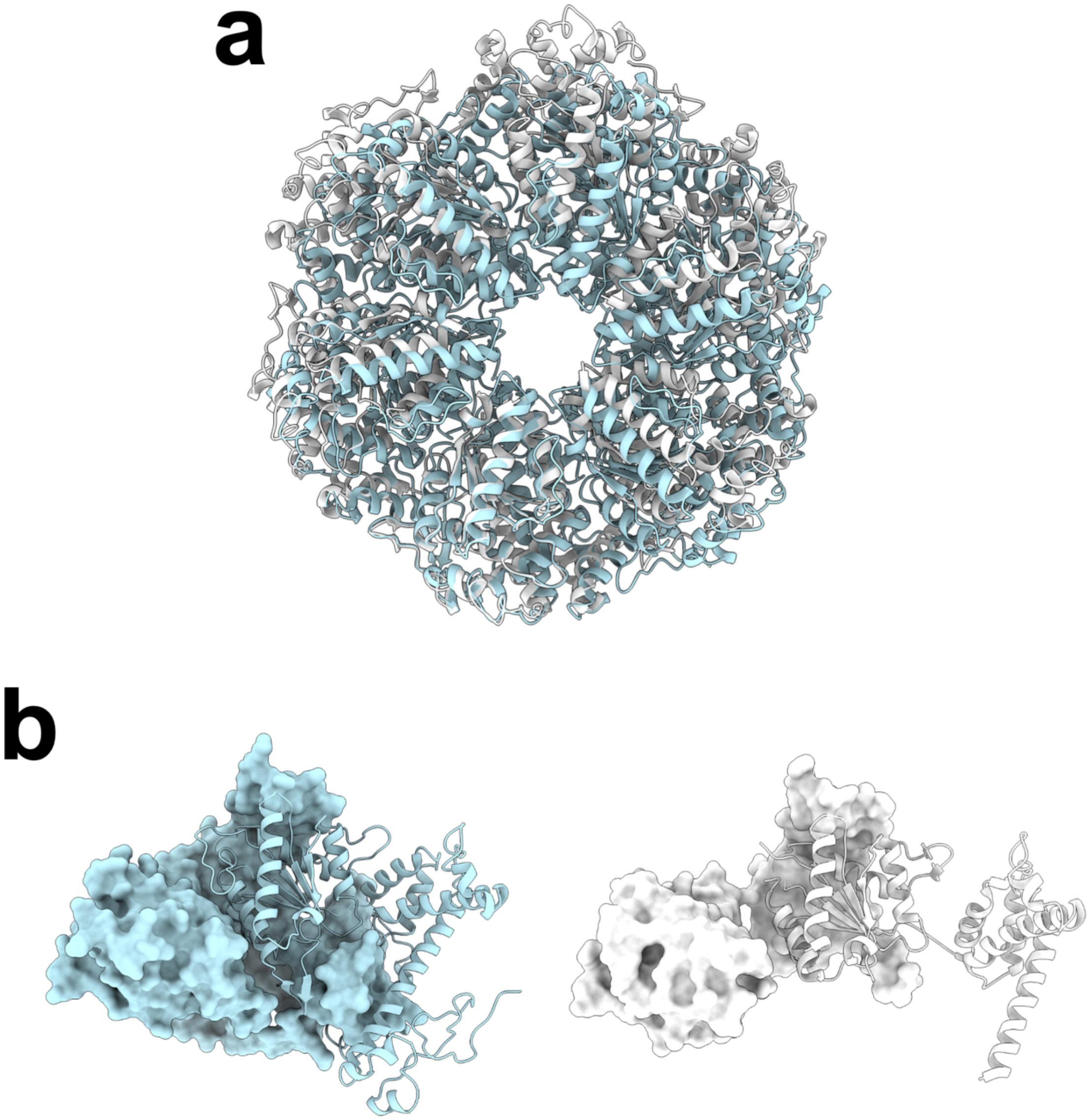


**Supplementary Fig. S3 | Structural superposition of AlphaFold3-predicted *So*αRca structure with tobacco Rubisco activase (*Nt*Rca) structure (PDB code: 3ZW6). a,** Superimposed structures. The RMSD of the superimposed structures is 0.703 Å. Color codes: light blue – predicted structure; and white – *Nt*Rca. **b,** Interactions between the two adjacent protomers. One is shown in cartoon and the other in surface representation.

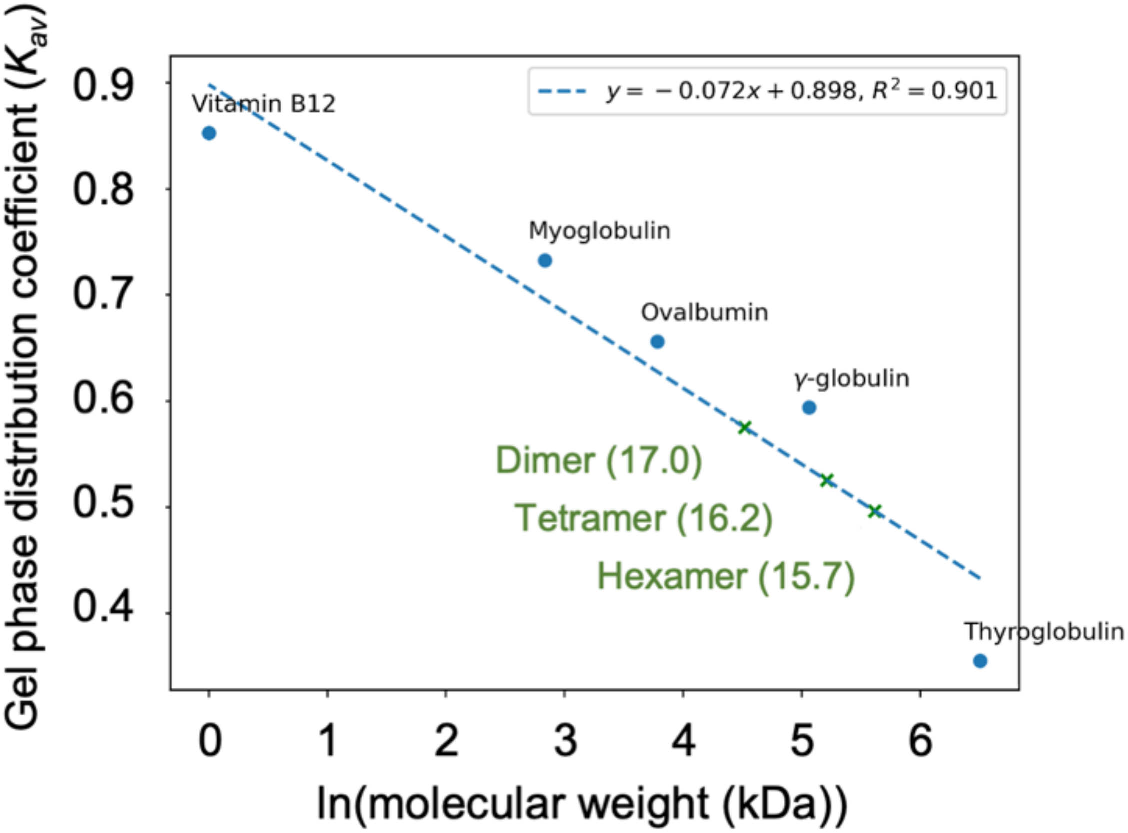


**Supplementary Fig. S4 | Regression line plot of protein standards for the size-exclusion Superose 6 Increase 10/300 column (Cytiva, Marlborough, MA).** Protein standards used are vitamin B12 (1 kDa), myoglobulin (17 kDa), ovalbumin (44 kDa), γ-globulin (158 kDa), and thyroglobulin (670 kDa). The predicted *So*Rca in various oligomers correspond to the elution volumes of 15.7 mL (hexamer), 16.2 mL (tetramer), and 17.0 mL (dimer).

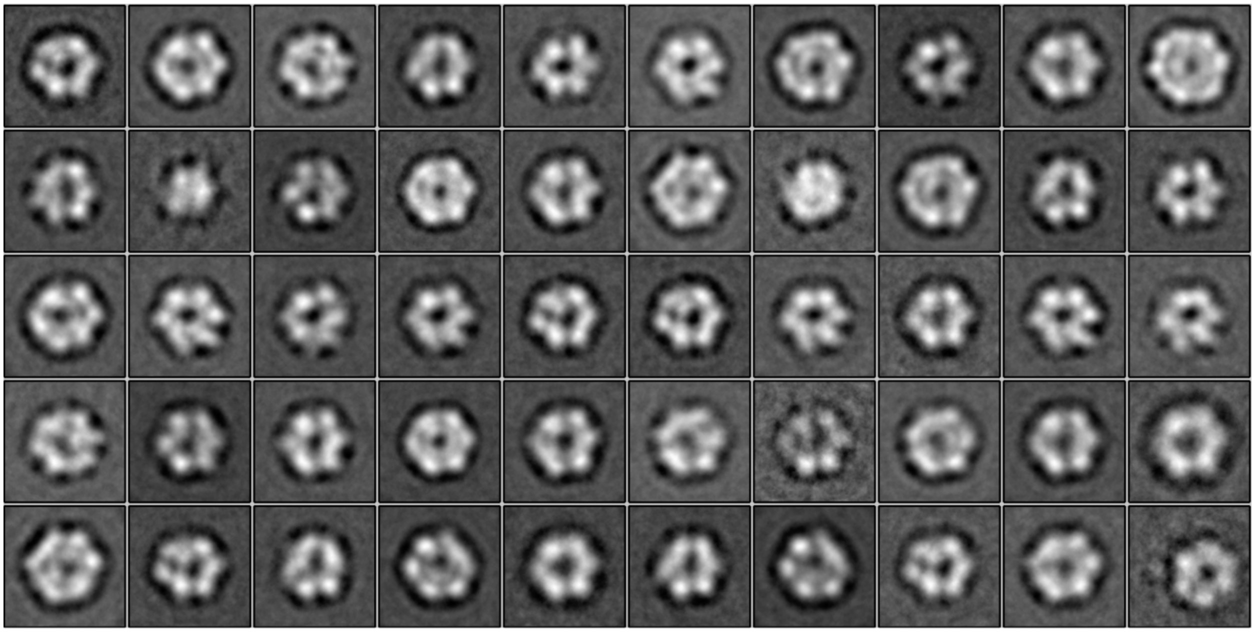

**Supplementary Fig. S5 | Two-dimensional (2D) class averages of negatively stained *So*Rca$^{66-359}$.** 2D classification was subjected by $k = 50$. Box length is 223 Å.

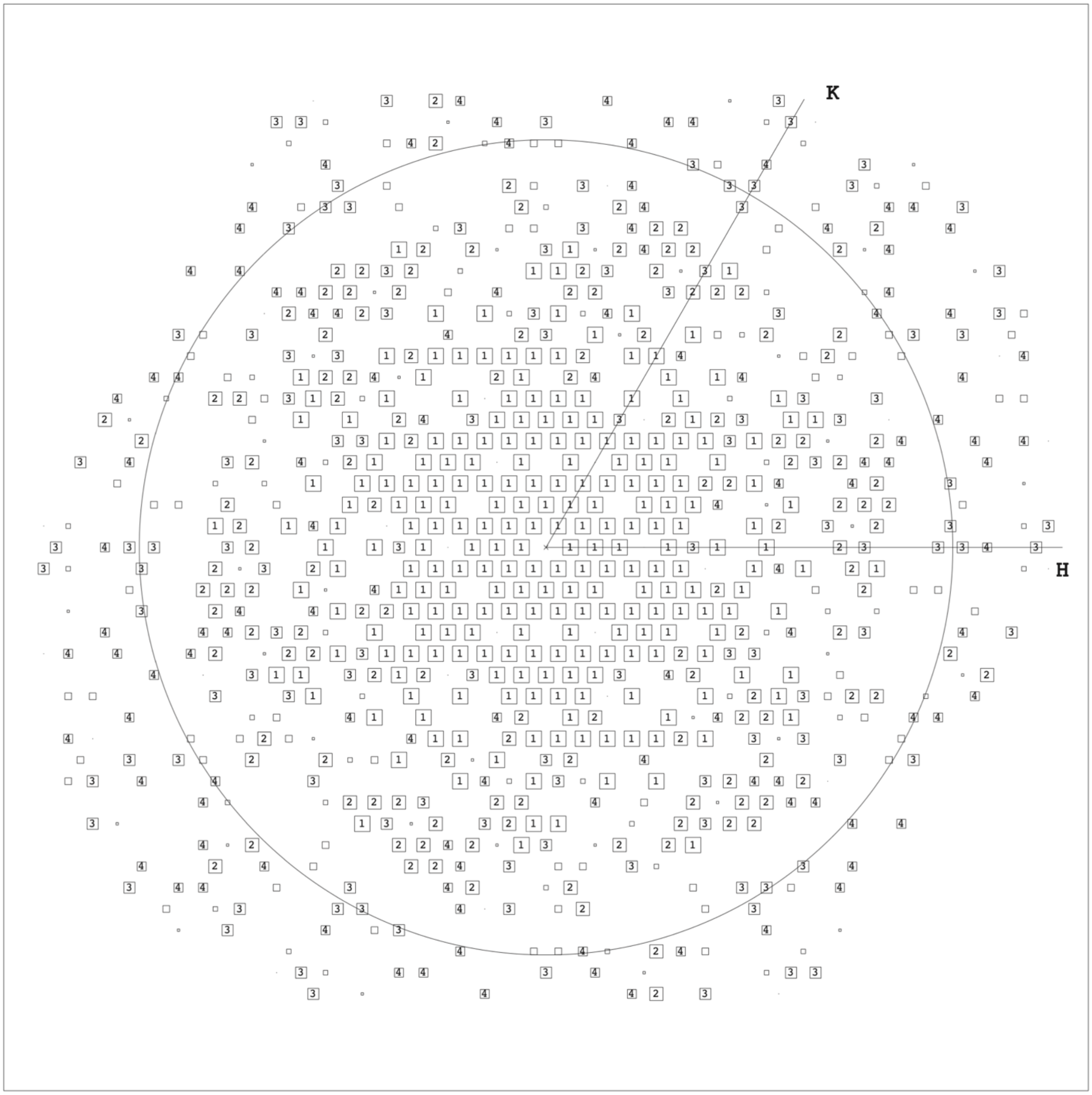


**Supplementary Fig. S6 | IQ-plot of Fourier reflections of the *So*Rca$^{66-359}$ 2D crystal.** The resolution circle indicates 6 Å resolution.

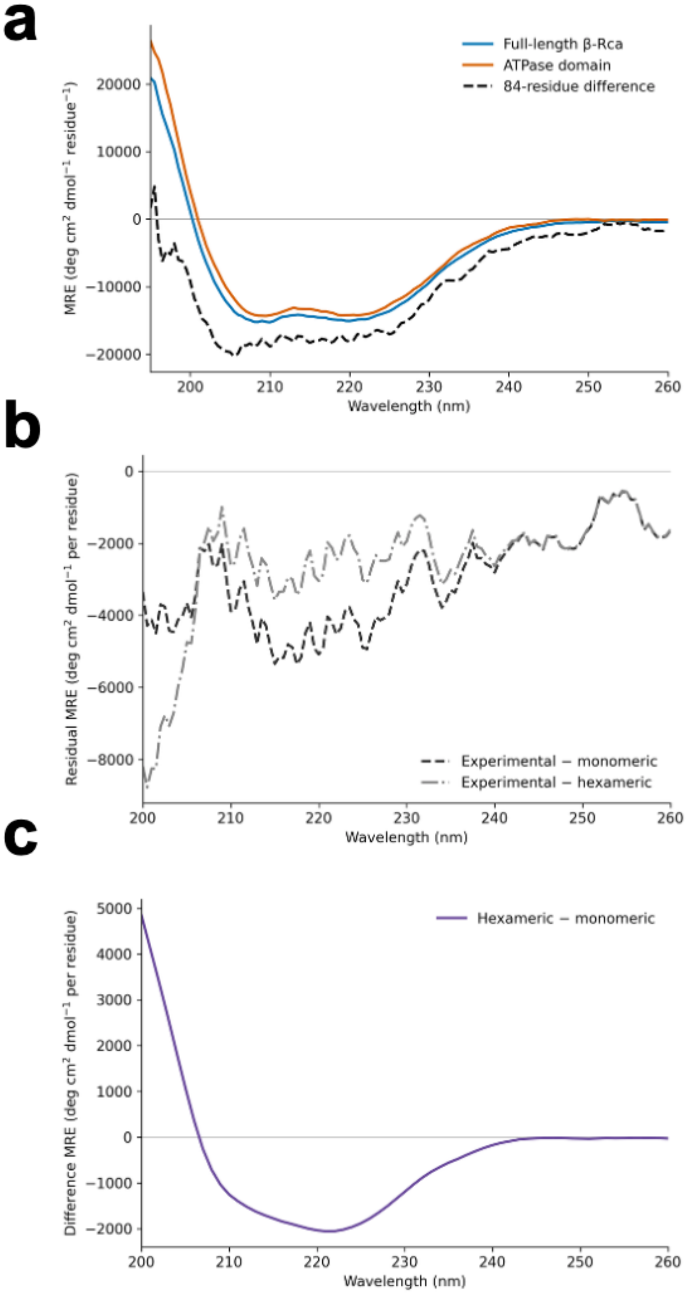


**Supplementary Fig. S7 | CD analysis of full-length *So*β-Rca and the truncated ATPase domain. a,** Experimental far-UV CD spectra of full-length *So*β-Rca and the truncated ATPase domain, alongside the calculated 84-residue difference spectrum. **b,** Residual CD spectra calculated by subtracting the SESCA-predicted spectra of the combined NTD and CTD from the experimental 84-residue difference spectrum. The monomer-derived (black dashed line) and hexamer-derived (gray dash-dotted line) residuals illustrate the wavelength-dependent discrepancies between the experimental and predicted spectra. **c,** Difference between the hexamer- and monomer-derived SESCA spectra of the combined NTD and CTD, highlighting predicted assembly-associated secondary structural differences.

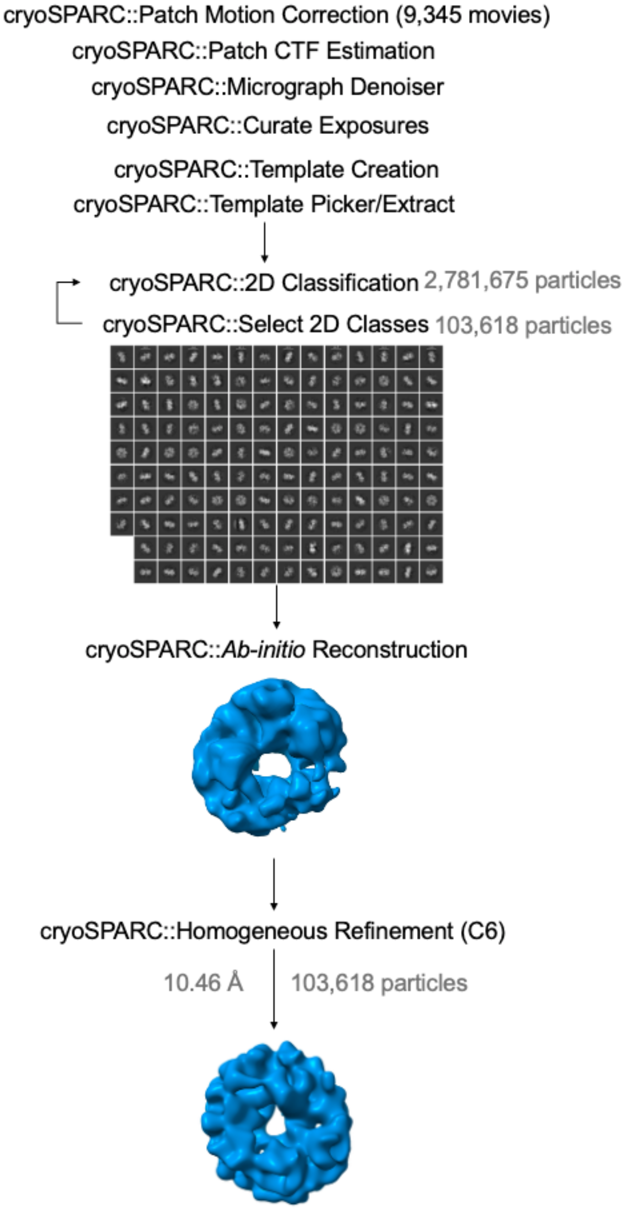


**Supplementary Fig. S8 | Workflow of the single-particle cryo-EM reconstruction of full-length *So*βRca.**

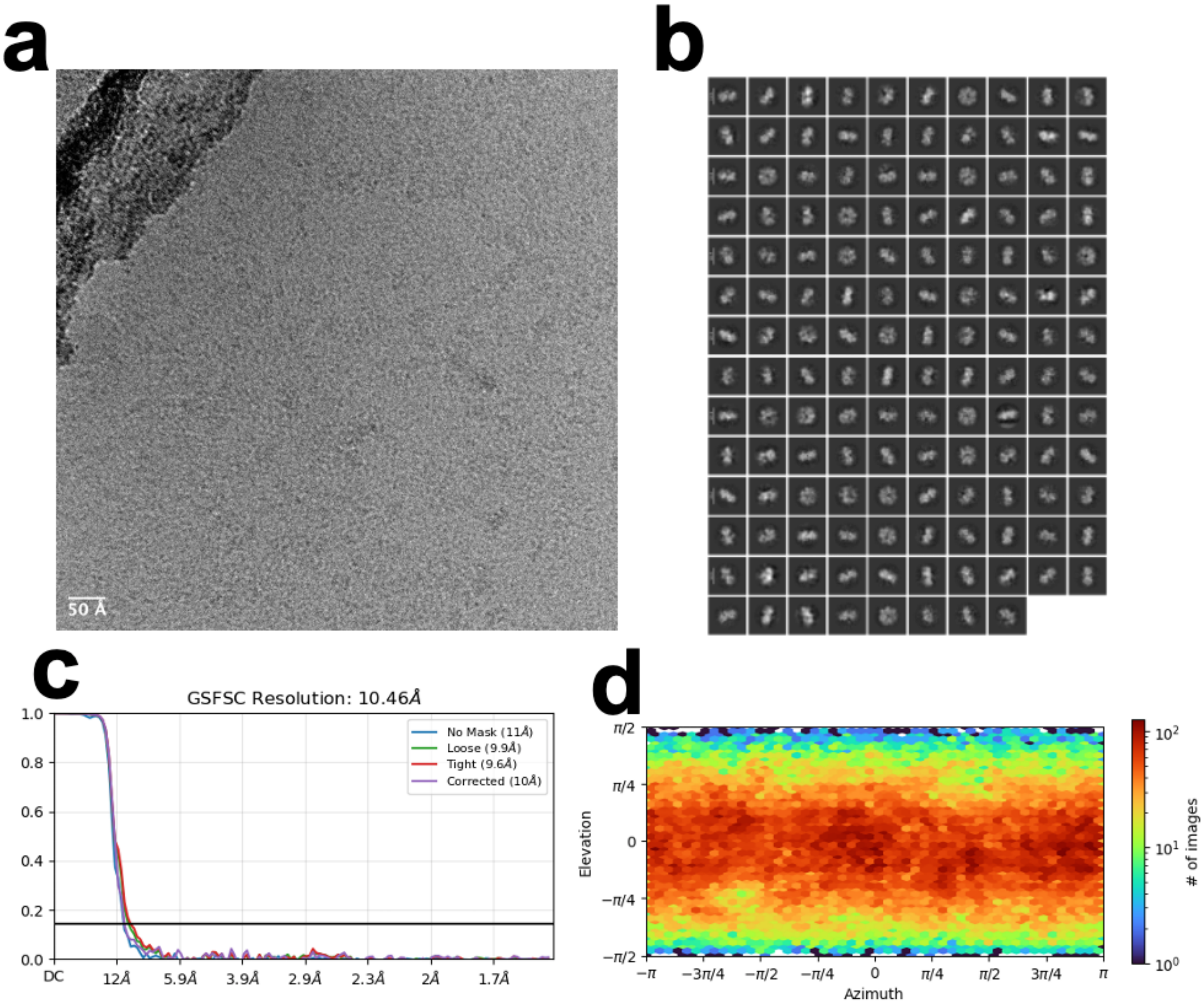


**Supplementary Fig. S9 | Single-particle cryo-EM analysis of full-length *So*βRca.** **a,** Electron micrograph of full-length *So*βRca. Scale bar indicates 50 Å. **b,** Class averages of 2D projections **c,** Fourier shell correlation (FSC) plot of the 3D reconstruction. The resolution was determined using the gold standard FSC criteria at 0.143 cutoff. **d,** Euler angle distributions of the particle images for the reconstruction.

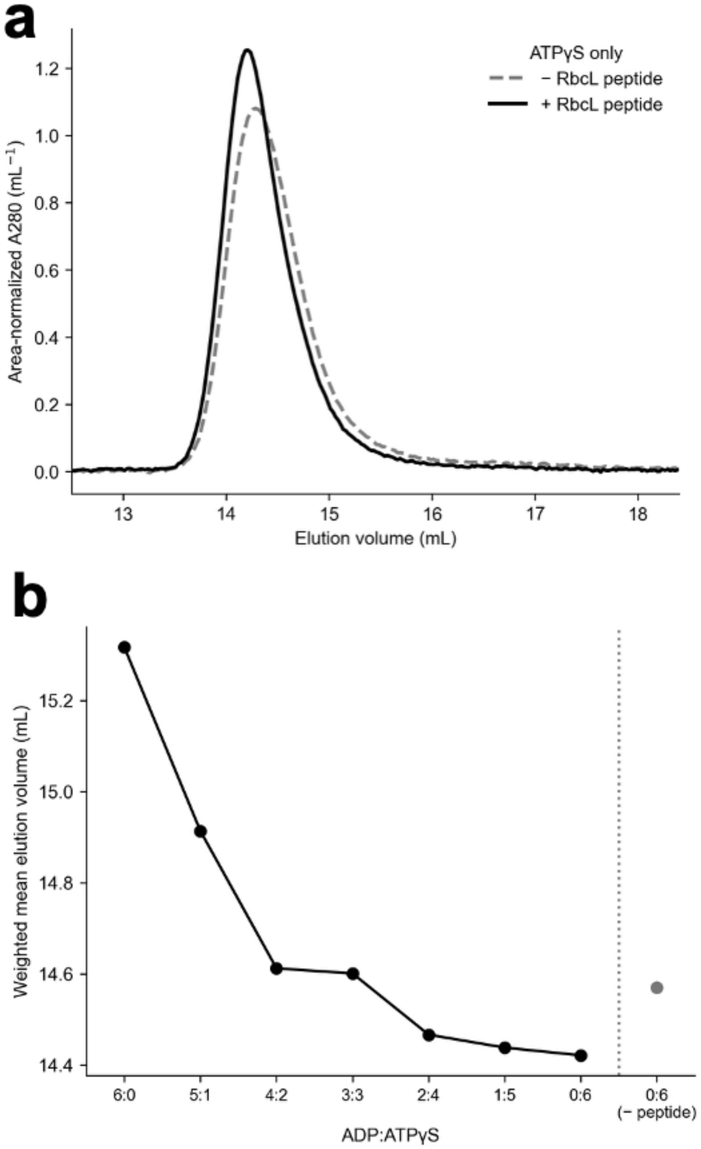


**Supplementary Fig. S10 | Analysis of SEC profile of the designed N-terminal RbcL mimic with full-length *So*βRca.** **a,** Area-normalized SEC profile of full-length *So*βRca in the presence (solid line) and absence (dashed line) of *So*$RbcL^{1-28}$ under ATPγS-only conditions. **b,** Absorbance-weighted mean elution volumes of full-length *So*βRca in the presence of *So*$RbcL^{1-28}$ at varying ADP:ATPγS ratios. Weighted mean elution volumes were calculated from the integrated absorbance at 280 nm over the major SEC peak (12.5 – 18.4 mL). The gray circle represents the ATPγS-only control in the absence of *So*$RbcL^{1-28}$.

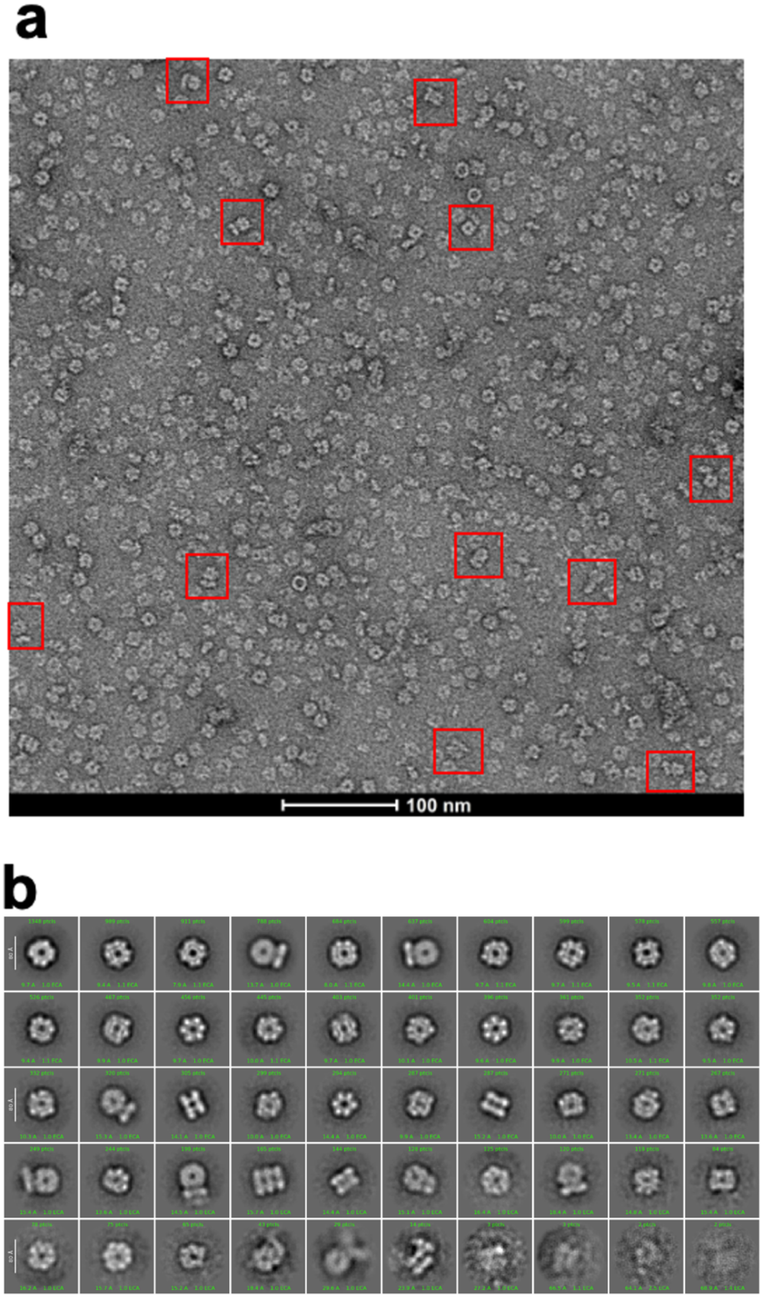


**Supplementary Fig. S11 | Negative-stain EM analysis of the *So*Rubisco-βRca assembly.** **a,** Electron micrograph of negatively stained assembled samples. Representative red boxes show complexed particles exhibiting ‘side-on’ binding. Scale bar shows 100 nm as indicated. **b,** Two-dimensional (2D) class averages of negatively stained *So*Rubisco-βRca assembly with assigned $k = 50$. Box length is 183 Å.

### SUPPLEMENTARY TABLES

**Supplementary Table 1. Sequence identity of *So*Rca to Rca from other species.**

| (%) | ***Os*Rca** | ***At*Rca** | ***Nt*Rca** | ***Nos*Rca** |
| --- | --- | --- | --- | --- |
| **NTD** | 59.7 | 59.7 | 58.1 | N/A |
| **ATPase** | 84.9 | 85.6 | 85.6 | 58.6 |
| **CTD** | 64.7 | 82.4 | 70.6 | N/A |

**Supplementary Table 2. Phase residuals of the *So*Rca$^{66\text{-}359}$ 2D crystal in various resolution ranges.**

| Resolution range (Å) | IQ | | | | | | All IQs |
|---|---|---|---|---|---|---|---|
| | **1** | **2** | **3** | **4** | **5** | **6** | |
| 1000.0 – 14.2 | 9.5<br>53 | 27.0<br>41 | 38.9<br>20 | 30.2<br>13 | 30.4<br>7 | 47.9<br>2 | 22.7<br>136 |
| 14.2 – 10.1 | 24.4<br>1 | 19.4<br>17 | 47.2<br>25 | 51.4<br>23 | 65.3<br>19 | 70.9<br>13 | 49.8<br>98 |
| 10.1 – 8.2 | 7.3<br>1 | 5.6<br>2 | 72.1<br>7 | 79.6<br>8 | 23.3<br>4 | 88.5<br>8 | 65.4<br>30 |
| 8.2 – 7.1 | | | 96.7<br>2 | 22.9<br>8 | 52.1<br>15 | 65.5<br>12 | 52.5<br>37 |
| 7.1 – 6.4 | | | | 69.7<br>3 | 90.2<br>4 | 97.2<br>6 | 88.7<br>13 |
| 6.4 – 5.8 | | | | 85.5<br>4 | 110.2<br>2 | 68.8<br>4 | 83.7<br>10 |
| 5.8 – 5.4 | | | | | 74.0<br>3 | 63.0<br>4 | 67.7<br>7 |
| 5.4 – 5.0 | | | | 156.8<br>2 | 73.0<br>5 | 37.4<br>4 | 75.3<br>11 |
| 5.0 – 4.7 | | | | 134.8<br>1 | 54.8<br>4 | 77.3<br>3 | 73.3<br>8 |
| 4.7 – 4.5 | | | | 51.0<br>3 | 46.9<br>2 | 60.6<br>6 | 55.5<br>11 |
| | 9.7<br>55 | 24.1<br>60 | 49.2<br>54 | 54.6<br>65 | 58.6<br>65 | 70.4<br>62 | |

Overall phase residual: 45.320°; Number of spots: 361

**Supplementary Table 3. Internal phase residuals of all possible plane groups for the two-dimensional crystal image of the *So*Rca$^{66\text{-}359}$ crystal.**

| Two-sided plane group | Phase residual (degrees)[a] | Number of comparisons | Target residual (degrees)[b] |
| --- | ---: | ---: | ---: |
| $p1$ [c] | 28.7 | 306 | |
| $p2$ | 53.5 | 153 | 42.3 |
| $p12\mathrm{b}$ | 73.1 | 74 | 30.1 |
| $p12_1\mathrm{b}$ | 70.0 | 74 | 30.1 |
| $c12\mathrm{b}$ | 73.1 | 74 | 30.1 |
| $p222$ | 76.7 | 301 | 35.6 |
| $p222_1\mathrm{b}$ | 68.4 | 301 | 35.6 |
| $p22_12_1$ | 68.4 | 301 | 35.6 |
| $c222$ | 76.7 | 301 | 35.6 |
| $p4$ | 72.0 | 293 | 35.8 |
| $p422$ | 79.8 | 632 | 32.0 |
| $p42_12$ | 79.7 | 632 | 32.0 |
| $p3$ | 35.8 | 208 | 28.7 |
| $p3_12$ | 65.8 | 472 | 29.0 |
| $p32_1$ | 64.2 | 486 | 29.3 |
| ***p6*** | **35.7** | **569** | **32.3** |
| $p622$ | 60.9 | 1111 | 30.5 |

Internal phase residuals were determined using the program ALLSPACE (Valpuesta et al., 1994) using spots from IQ1 to IQ5 to a resolution of 6 Å.

[a] Phase residual *versus* other spots (90° random).

[b] Target residue based on the statistics taking Friedel weight into account.

[c] No phase comparison is possible for space group $p1$, and the listed numbers are theoretical phase residuals based on the signal-to-noise ratio of the observed reflections in the Fourier transform.

**Supplementary Table 4. Proportion of secondary structures of full-length *So*βRca and *So*Rca$^{66\text{-}359}$ ATPase domain.**

| Proteins | Source | Helix (%) | Strand (%) | Other (%) |
| --- | --- | --- | --- | --- |
| **Full-length *So*βRca** | Experimental | 44.0 ± 6.6 | 4.5 ± 5.7 | 51.5 ± 5.9 |
| | AF3 monomer | 46.5 | 5.4 | 48.3 |
| | AF3 hexamer | 47.2 | 6.9 | 45.9 |
| ***So*Rca$^{66\text{-}359}$ ATPase domain** | Experimental | 45.0 ± 6.7 | 8.8 ± 6.2 | 46.2 ± 5.1 |
| | AF3 monomer | 41.4 | 6.1 | 52.4 |
| | AF3 hexamer | 42.3 | 7.5 | 50 |

**Supplementary Table 5. Single-particle cryo-EM data collection, refinement, and validation statistics of full-length *So*βRca.**

| | ***So*βRca (**EMD-90713**)** |
| --- | ---: |
| **Data collection and processing** | |
| Magnification | 165,000 |
| Voltage (kV) | 300 |
| Electron exposure ($e^-/Å^2$) | 33.7 |
| Defocus range (μm) | -0.5 - -2.5 |
| Pixel size (Å) | 0.7341 |
| Symmetry imposed | C6 relaxed to C1 |
| Initial particle images | 2,781,675 |
| Final particle images | 103,618 |
| Map resolution (Å) | |
| FSC threshold at 0.143 | 10.46 |
